# Harnessing Tangential Flow Filtration and Bioinspired Materials to Enhance Transduction and Select Distinct Populations for Integrated CAR T-Cell Manufacturing

**DOI:** 10.64898/2026.12.11.773375

**Authors:** Eric D. Slaughter, Aida López Ruiz, Jacob McCoskey, Jonathan Steen, Joseph Almasian, William S. Trout, Zaining Yun, Kartik Bomb, Paige J. LeValley, Aparajita Chatterjee, Tatiana C. Paredes-Santos, Dustin S. Chang, Christina Carbrello, Abraham M. Lenhoff, Catherine A. Fromen, April M. Kloxin

**Author notes:** Corresponding Authors: **April M. Kloxin** – Department of Chemical and Biomolecular Engineering, Department of Material Science, University of Delaware, Newark DE, 19716, United States;, **Catherine A. Fromen –** Department of Chemical and Biomolecular Engineering, Department of Biomedical Engineering, University of Delaware, Newark DE, 19716, United States.

## Abstract

CAR T-cell therapies have transformed the cancer treatment landscape yet continue to face barriers to broader clinical use, owing in part to challenges in manufacturing. While commercial CAR T manufacturing platforms have improved process integration and reduced contamination, opportunities remain to enhance viral transduction efficiency and incorporate physiologically relevant microenvironments that promote desirable T-cell phenotypes and functional properties, ultimately improving product quality. We recently established the utility of tangential flow filtration (TFF) for enhancing transduction of human T-cells with a model lentivirus and bioinspired hydrogels for promoting T-cell activation, indicating promise in cell therapy manufacturing. Here, we integrate these approaches in a TFF bioreactor incorporating ligand-functionalized hydrogel-coated membranes (HCMs), creating a multifunctional materials-based platform that combines efficient viral transduction, selective enrichment of T-cell populations, and modulation of T-cell phenotypes, yielding enhanced killing efficacy. At low multiplicities of infection, the TFF/HCM increased transduction efficiencies 5-fold relative to static and 1.5-fold relative to spinfection while reducing vector copy number relative to these conventional approaches. A scaled-down device then was designed to facilitate process optimization while minimizing material requirements, demonstrating the adaptability of the platform across processing scales. Notably, functionalization of the HCM with anti-CD8 enabled 2-fold enhancement in transduction of the selected population, which was enriched 2-fold in CD8+ T-cells to provide a total 4-fold enhancement of CAR+ CD8+ T-cells. Importantly, the engineered TFF/HCM microenvironment supported T-cell activation and desired memory phenotypes in tandem with other processing steps, producing CAR T-cells with 2-fold greater killing efficacy of cancer cells *in vitro*. Collectively, these findings demonstrate that integrating functional hydrogel-membrane interfaces with TFF enables multiple CAR T-cell manufacturing operations within a single platform, offering a versatile materials-based approach to improve manufacturing efficiency and the functional properties of engineered cell therapy products.

## 1. INTRODUCTION

Autologous chimeric antigen receptor (CAR) T-cell therapies have become an important tool for the treatment of cancer with several therapies approved for use by the FDA.^1^ CAR T-cells have shown especially promising performance in the treatment of hematological cancers. For example, in the treatment of relapsed/refractory acute lymphoblastic leukemia, CAR T therapy patients achieved complete remission rates of 90% compared to 38% in chemotherapy patients.^2^ Comparably, in refractory large B-cell lymphoma, 2-year survival rates for CAR T were at 54% compared with 20% for chemotherapy.^3^ Despite these successes, broader clinical adoption remains constrained in part by complex and costly manufacturing processes that can contribute to product variability and high costs ($373,000-$475,000 per treatment).^4–7^ CAR T-cell manufacturing typically involves 3 main unit operations: activation to stimulate T-cell proliferation and develop tumor-killing phenotypes, transduction to introduce the CAR transgene using lentivirus, and expansion to generate sufficient cells for therapeutic dosing. A critical contributor to cost is the lentiviral vector used in transduction, which can constitute up to nearly 40% of the manufacturing cost.^8, 9^ This great expense is in part due to low utilization efficiency of the virus, which necessitates high vector doses (multiplicities of infection, MOI) to compensate.^10–12^ Additionally, the ratio of helper (CD4+) and cytotoxic (CD8+) T-cell populations has been shown to impact CAR T efficacy, and few handles exist to control these populations in most manufacturing processes.^13^ Further, the activation step is often a common problem point that leads to inconsistencies in phenotype (e.g., memory T-cell populations) and exhaustion that impact long-term treatment efficacy.^14–16^ These outstanding challenges motivate the development of integrated manufacturing strategies that improve vector utilization while providing engineered microenvironments capable of regulating T-cell activation, phenotype, and function.

Traditional CAR T manufacturing processes have relied on relatively simple culture systems, including T-flasks and gas-permeable culture bags, with more recent developments incorporating specialized culture vessels and flow (e.g., G-Rex membrane bioreactor).^17^ However, these approaches often require manual manipulations that come with a risk of operator error, contamination, and process variability, driving the field in the direction of more automated platforms (e.g., Miltenyi Biotec CliniMACS Prodigy, Lonza Cocoon, Cytivia Sefia).^18^ Although these platforms have improved process integration and reduced manual interventions, fundamental limitations remain in transduction efficiency and control over T-cell phenotype. For example, studies comparing automated platforms with conventional static culture approaches have reported comparable or lower transduction efficiencies.^19–21^ While many automated platforms integrate cell selection technologies (e.g., magnetically activated cell sorting, MACS), these operations are commonly used for initial enrichment of pan CD3+ or both CD4+/CD8+ populations, rather than actively controlling and adjusting the CD4/CD8 ratio.^22^ Further, typical activation approaches (e.g., antibody-functionalized Dynabeads or Tissue Culture Plastic) bias toward CD4+ expansion, potentially shifting the CD4/CD8 ratio away from compositions associated with improved therapeutic outcomes (e.g., CD4/CD8 ∼ 1).^23–27^ The conventional substrates used in these processes also present stimulatory ligands in a non-physiological manner from rigid surfaces, influencing T-cell differentiation and the functional properties of the resulting CAR T-cells.^28^ Scalable unit operations that integrate efficient transduction and selective cell enrichment with engineered cell–material interfaces that regulate T-cell activation and phenotype offer a promising strategy to improve manufacturing efficiency and product efficacy.

Innovative, preclinical technologies have been developed toward addressing current manufacturing limitations through improved viral transport and engineered cell-material interfaces. For example, microfluidic platforms have been developed to enhance transduction through improving viral mass transport.^11, 29^ Additionally, materials that mimic the physiological mechanics of the native extracellular matrix (ECM) during antigen presentation have been shown to maintain more efficacious cell phenotypes.^30–32^ Accordingly, compliant materials have been integrated in nanoparticles, microparticles, and two– and three-dimensional (2D/3D) scaffolds for enhancing T-cell function.^30, 33–37^ However, translating many of these approaches to clinically relevant manufacturing scales remains challenging. To bridge this gap, we recently established a tangential flow filtration (TFF) platform that integrates a hydrogel-coated membrane (HCM), combining flow-enhanced lentiviral transduction with a mechanically tunable interface (**Figure 1a**). The TFF configuration enables tangential flow along the membrane surface and permeate flow through the membrane for promoting interactions between retained T-cells and lentiviral vectors while supporting medium exchange. The HCM consists of a biocompatible hydrogel containing biotin groups for ligand functionalization and light-cleavable crosslinks with control of substrate modulus and on-demand dissolution (**Figure 1b**). Using this platform, we previously demonstrated 3-fold greater transduction of Jurkat T-cells and 4–9-fold greater transduction of primary human CD3+ T-cells with a model GFP-encoding lentiviral vector relative to static transduction methods.^38^ Separately, we demonstrated that HCMs functionalized with combinations of T-cell stimulatory ligands (anti-CD3, anti-CD28, anti-OX40, and anti-4-1BB) could modulate T-cell phenotype and enhance functional responses.^39^ Together, these findings motivate the integration of flow-enhanced transduction and engineered cell–material interactions into a multifunctional platform capable of supporting viral transduction, selective T-cell enrichment, and modulation of cell phenotype during CAR T-cell manufacturing.

**Figure 1.**
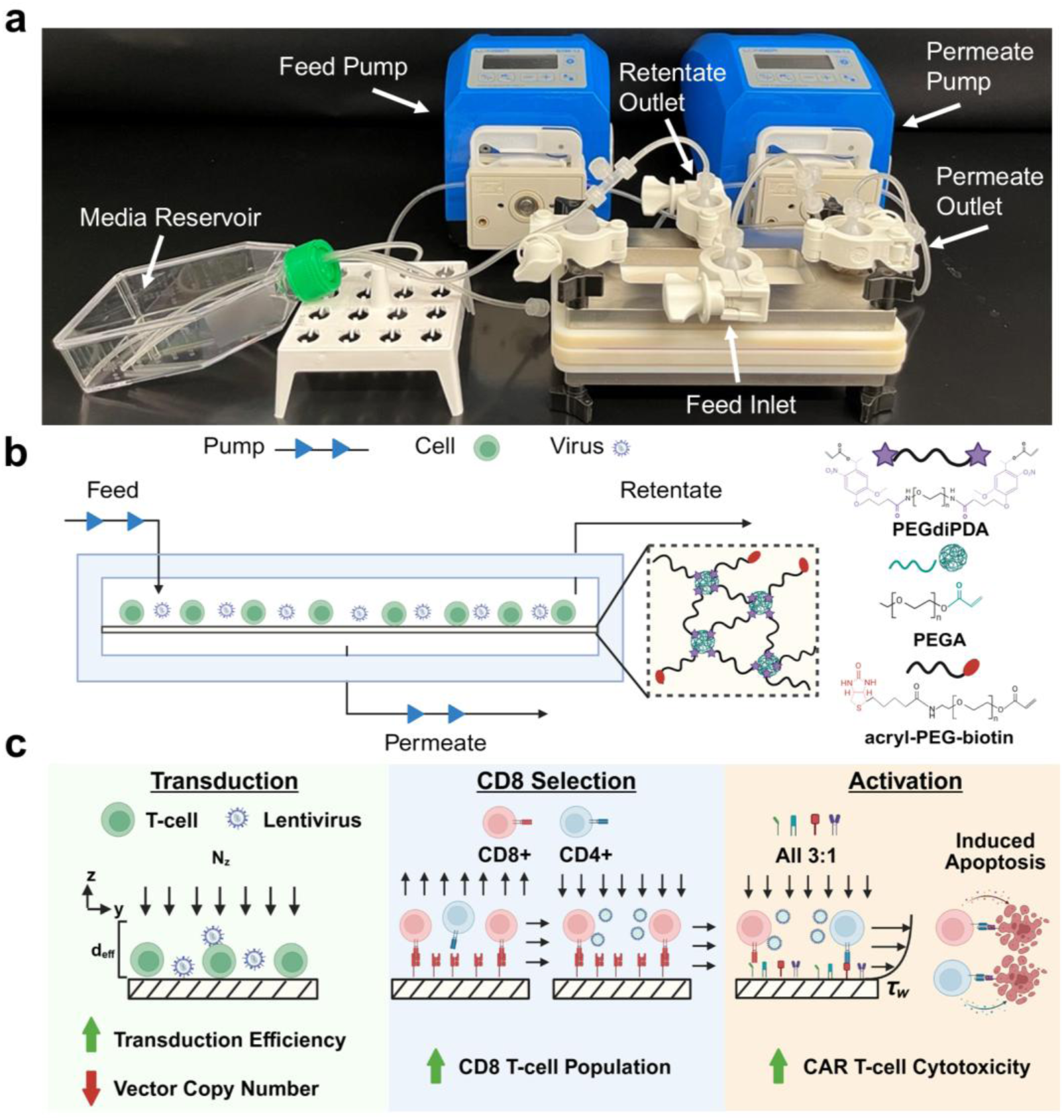
(a) TFF device with reservoir and pumps. (b) Schematic of TFF device cross section with integrated hydrogel coated membrane (HCM). The HCM operates as a size-exclusionary membrane that enables fluid flow *1)* through the membrane to concentrate cells and virus and *2)* tangential to the membrane for growth medium perfusion. Flow is mediated by two peristaltic pumps and a reservoir where the TFF has one fluid inlet (feed) and two fluid outputs (permeate, flow-through; retentate, tangential). Cells and virus are loaded through the feed, distributed across the HCM by tangential flow, and then concentrated on the HCM by flow-through. (c) Approach for integrating functionalized HCMs and TFF for transduction, selection, and activation unit operations within CAR T-cell manufacturing process. (left) Transduction harnesses the TFF permeate flux (N_z_) and cell/virus densities to manipulate the effective viral layer (d_eff_) and thereby enhance transduction and reduce vector copy number. (middle) CD8 selection utilizes an HCM functionalized with anti-CD8 antibodies and TFF permeate and feed flowrates to capture and enrich CD8+ T-cells. (right) Activation utilizes the wall shear stress (τ_w_) and All 3:1 activation ligand composition to enhance the killing efficacy of resulting CAR T-cells. Panel (b) and (c) created with BioRender.com.

In this work, we sought to establish a multifunctional TFF/HCM platform capable of integrating several key operations in CAR T-cell manufacturing. Building from our previous study, we investigated whether increasing the local concentration of target cells and virus by tuning cell density could further enhance TFF transduction.^11, 40^ We then examined whether reducing the active membrane area in the TFF could preserve transduction enhancements while decreasing material requirements, providing insight into the adaptability of the platform across processing scales. To expand the functionality of the engineered HCM/TFF, we investigated the use of immobilized anti-CD4 or anti-CD8 for selective enrichment of CD8+ T-cells by either negative or positive selection, respectively. Integrating these findings, we then evaluated whether T-cells could be maintained and processed inside the TFF/HCM for a range of combined or tandem unit operations including cell selection, transduction, and activation.

To achieve this, we first examined the effects of a range of cell densities on transduction efficiency and vector copy number (VCN) with model virus and cells, comparing TFF/HCM to traditional static and spinfection approaches. We then designed a scaled-down TFF to evaluate the effect of TFF active area on operating membrane permeability, transduction efficiency, and cell viability and recovery. We next investigated antibody-functionalized HCMs to selectively capture or deplete primary human T-cell subsets within the TFF platform, probing parameters for controlling the CD4/CD8 ratio via positive or negative selection. Positive selection then was examined in combination with *in-situ* transduction with CAR lentivirus and the photo-release of captured cells. This culminated in the evaluation of activation, phenotype, proliferation, and exhaustion of T-cells in the TFF, demonstrating an integrated process with different TFF/HCM unit operations for producing functional CAR T-cells (**Figure 1c**). We found that increasing cell density further enhanced transduction efficiency while reducing fluorescence-estimated VCN with scalability. The TFF/HCM platform was successful in facilitating positive selection of CD8+ cells for a CD4/CD8 ratio of ∼1 and enriching the CAR+ when combined with transduction. T-cells continued to activate in the TFF, and by the end of expansion, exhibited relevant phenotypes and enhanced killing efficacy. Together, these findings establish the TFF/HCM platform as a modular, materials-enabled approach for integrating multiple CAR T-cell manufacturing operations while improving transduction efficiency, controlling cell population composition, and supporting functional properties of the resulting therapeutic cells.

## 2. MATERIALS AND METHODS

### 2.1 Materials

All specialty reagents used are specified in the methods subsections below as described. All antibodies were purchased from Biolegend (San Diego, CA) unless otherwise noted. All cell culture was performed in sterile incubators set to 37 °C and 5% CO_2_ unless otherwise noted.

### 2.2 Formation of Hydrogel-Coated Membranes

300 kDa regenerated cellulose (RC) flat sheet membranes were provided pre-cut for usage in the large format TFF by our collaborators at MilliporeSigma (Bedford, MA). For usage in the small format TFF, our collaborators provided a template to cut appropriately sized small membrane rectangles from the larger pre-cut membranes. RC membranes for use in either the large or small format were laid flat on a glass draw plate glossy side up. The monomer solution consisted of 4.1 wt% PEGdiPDA (synthesized according to Kloxin et al.^41^ and Kharkar et al.^42^ with ^1^H-NMR characterization for each batch as described in Lopez Ruiz et al.^39^), 3.4 wt% PEG methyl ether acrylate (M_n_ ≈ 480 Da, MilliporeSigma, Burlington, MA), 1 mg/mL biotin-PEG-acrylate (M_n_ ≈ 5 kDa, Nanocs, New York, NY), and 3 wt% lithium phenyl-2,4,6-trimethylbenzoylphosphinate (LAP) (synthesized according to Fairbanks et al.^43^, with ^1^H-NMR characterization as described in Lopez Ruiz et al.^39^), all dissolved in sterile no calcium, no magnesium PBS (ThermoFisher, Waltham, MA). Membranes were then coated with a thin film of monomer solution (750 μL for the large TFF membrane (full area ∼133 cm^2^), 283 μL for the small TFF membrane (full area ∼ 50 cm^2^)) with a 50-μm wet film applicator wire (Gardco, Pompano Beach), and the applicator was rolled back and forth to ensure an even coating. Coated membranes were then exposed to collimated visible light (400-500 nm, 5 mW/cm^2^; Omnicure with bandpass filter (Excelitas Technologies, Mississauga, ON Canada) calibrated using a radiometer set to measure at 405 nm) for 75 s (for small TFF and static rounds, large TFF HCM requires 75 s in two different locations to polymerize the entire area, 150 s total as reported previously).^38^ HCMs were then transferred to a glass container and incubated in 70 % ethanol for 10 min to sterilize and pre-wet the membrane. The ethanol solution was then removed and replaced with sterile PBS, and the HCM was allowed to swell overnight at room temperature. HCMs were either used immediately, functionalized, or stored at room temperature for up to a week.

### 2.3 Functionalization of HCMs

In the selection experiments, small TFF HCMs were functionalized with anti-human CD8 antibody (Clone SK1) via avidin-biotin chemistry, or with anti-CD4 antibody (Clone A161A1) in pilot experiments. HCMs were first blocked with a solution of 1 wt% bovine serum albumin (BSA, MilliporeSigma) in PBS for 1 hr at room temperature, followed by a 4 hr incubation with 50 μg/mL of NeutrAvidin (NA; ThermoFisher) at room temperature in the 1 wt% BSA solution. HCMs were then washed with PBS (1× 15 min) and incubated overnight at 4 °C with 10 μg/mL of biotin anti-human CD8 antibody (SK1, 344720) in 1 wt% BSA solution to be used either immediately or stored up to a week. Immediately before use, HCMs were washed with sterile PBS (1× 15 min). Volumes of solution were at least 6 mL to ensure coverage of the HCMs in 100 mm-by-100 mm petri dishes.

### 2.4 Jurkat T-Cell Culture

Jurkat (Clone E6-1) were used as an immortalized human T-cell line. Frozen cell stocks were obtained from ATCC (TIB-152, Manassas VA, RRID: CVCL_0367). Cells were cultured according to manufacturer recommendations in complete RPMI-1640 with L-glutamine (Corning, Corning NY) media supplemented with 10% v/v hiFBS (ThermoFisher) and 1% v/v penicillin-streptomycin (P/S, 5000 U/mL, ThermoFisher) and passaged to maintain cell density between 1×10^5^ and 1×10^6^ cell/mL in T75 culture flasks (Treated, Chemglass, Vineland NJ). For experiments Jurkat cells were used between passage 3 and passage 15.

### 2.5 Isolation of Primary T-Cells from PBMCs

Primary T-cells were isolated from deidentified human peripheral blood mononuclear cells (hPBMCs) purchased from Lonza (Basel, Switzerland). All primary cells used in selection experiments came from one healthy non-smoking donor (39-year-old black male, non-smoking). PBMCs were thawed and incubated for 2 hr in phenol-red-free RPMI-1640 medium (ThermoFisher) supplemented with 10% v/v hiFBS and 1% v/v P/S inside T75 flasks. Aggregates of clumped cell debris were removed using 20 μL pipette tips and the supernatant cell suspension was collected, leaving some adherent cells like monocytes attached to the tissue culture plastic. The cell suspension was then processed using the Human Pan T-Cell Isolation Kit from Miltenyi Biotec (Gaithersburg, MD) following the manufacturer’s protocol. Following isolation, CD3+ purity (>95% in all isolations) was assessed using flow cytometry (FACSAria Fusion, BD Biosciences, San Diego CA) with anti-human CD3-AF700 antibody (Clone SK7). Isolated T-cells were either directly used for experiments or frozen for later use in a recovery freezing medium (RPMI-1640 no phenol red, 10% v/v hi FBS, 10% v/v DMSO).

### 2.6 Activation of Primary T-Cells for Selection

Isolated human primary CD3+ T-cells were cultured in a T25 flask at ∼2×10^6^ cells per mL with a final volume of 5-6 mL in phenol-red-free RPMI 1640 supplemented with 10% v/v hiFBS, 1% v/v P/S, 50 IU/mL interleukin-2 (IL-2, Miltenyi Biotec), and a 1:1000 dilution of TransAct (Miltenyi Biotec) for 3 days.

### 2.7 Static Transduction with Lentibrite Virus

In an untreated flat-bottom clear 96 well plate, Jurkats were seeded at desired densities (4×10^4^ to 3×10^5^ cells/well) and mixed with virus particles of Lentibrite GFP lentivirus (MilliporeSigma) at MOI of 1 in 200 μL of complete RPMI media. Viral dosage volume was determined using the MOI, cell density, and manufacturer-listed viral titer. Cell-virus suspensions were incubated at 37 °C with 5% CO_2_ for 20 hr. After incubation, cells were transferred to 1.5 mL microcentrifuge tubes, counted with Trypan Blue, and centrifuged to remove viral particles at (300×g, 3 min). To assess transduction efficiency, cells were washed twice with FACS buffer (1 v/v% hiFBS in PBS; 300xg, 3 min) and were analyzed on a flow cytometer (ACEA NovoCyte, Agilent Technologies, Santa Clara CA).

### 2.8 Spinfection with Lentibrite Virus

In an untreated flat-bottom clear 96-well plate, Jurkats were seeded at desired densities (4×10^4^ to 3×10^5^ cells/well) and mixed with virus particles of Lentibrite GFP lentivirus (MilliporeSigma) at MOI of 1 in 200 μL of complete RPMI media. Viral dosage volume was determined using the MOI, cell density, and manufacturer-listed viral titer. Wells were then centrifuged at 800xg for 90 minutes at room temperature. The centrifuged plate was then incubated at 37 °C with 5% CO_2_ for 20 hr. After incubation, cells in suspension were transferred to 1.5 mL microcentrifuge tubes, counted with Trypan Blue, and centrifuged to remove viral particles at (300×g, 3 min). To assess transduction efficiency, cells were washed twice with FACS buffer (1% v/v hiFBS in PBS; 300×g, 3 min) and were analyzed on a flow cytometer (ACEA NovoCyte, Agilent Technologies).

### 2.9 TFF Flow-Cell Preparation

Two different sizes of custom 3D-printed TFF flow-cell were used in these studies, referred to as the small and large TFFs, and were designed and provided by MilliporeSigma. Prior to assembly, the 3D-printed plates were submerged in 70% v/v ethanol for 10 min to sterilize the plates. The plates were then washed with sterile autoclaved RO water, with water being exchanged 1× per day over 72 hr. All wash steps were performed under sterile conditions, and plates and their glass container were stored inside the incubator at 37 °C with 5% CO_2_. Following washing of the plates on the day of the run, parts used for the device assemblies were soaked in 70% v/v ethanol for 10 min, dried on sterile field drape (McKesson, Irving, TX), and assembled under sterile conditions inside a biosafety cabinet (BSC). Fluid flow through the devices and tuning was controlled using peristaltic pumps. For operations inside the BSC, Ismatec Reglo Pumps with 12 rollers (Cole-Palmer, Vernon Hills, IL) were used. Masterflex transfer tubing (C-flex, ID = 1/16”, VWR, Radnor, PA) and Ismatec 3-stop tubing (PVC, 1.65 mm ID, blue/blue/blue; Darwin Microfluidics, Paris, France) connected with 1/16” luer lock hose barbs (US Plastic Corp., Lima, OH) was flushed with 70% v/v ethanol for internal sterilization (10 min, 5 mL/min) and then flushed with sterile PBS to remove the ethanol. Tubing was then connected to the TFF. For transduction experiments, warmed complete RPMI-1640 media was pumped into the system through the feed side (5 mL/min for the large TFF, 1.425 mL/min for the small TFF, for achieving the same flux based on membrane area) until media came out the retentate side. Then the pump connected to the permeate side was turned on at (3.5 mL/min for the large TFF, 1 mL/min for the small TFF) until media also came out the permeate side. In selection experiments, instead of complete media, chilled 1% FACS buffer (1% v/v hiFBS in PBS) was used. Once media had made its way through the permeate side, the pumps were turned off, and the device was left at room temperature for 1-2 hrs.

### 2.10 Cell Counting and Viability

Cell counting and viability were assessed through staining with a 1:1 dilution of 0.4% Trypan Blue (ThermoFisher) and cell counting with the Countess 3 Automated Cell Counter with disposable Cell counting Chamber Slides (ThermoFisher).

### 2.11 TFF Flow Cell Transduction

Jurkats, subcultured as described in 2.4, were prepared in a volume of either 3 mL (for small TFF) or 10 mL (for large TFF) in a 15 mL conical (Chemglass) at the appropriate cell density necessary for the target cell coverage in that TFF (for example, to load 50 million cells in the large TFF, a concentration of 5 million cells/mL would be loaded in the 10 mL volume). 10% excess cell suspension was prepared to account for any losses during loading. Cells were then loaded into a sterile TFF, prepared as noted above, with peristatic pumps at 5 mL/min through the feed side for 2 min (1.425 mL/min for 4 min for the small TFF) and then both the feed and permeate pumps were turned on at 5 mL/min and 3.5 mL/min respectively for 8 min to concentrate the cells on the HCM (1.425 mL/min and 1 mL/min for 16 min for the small TFF). After the cells were loaded and concentrated on the HCM, a viral solution at the appropriate MOI was prepared (LentiBrite, MilliporeSigma) in 6 mL of complete RPMI media (2 mL for the small TFF). This viral solution was then loaded into the TFF through the feed side at 2 mL/min for 4 min (0.57 mL/min for 4min in the small TFF) and then both the feed and permeate pumps were turned on at 2 mL/min and 1.5 mL/min (0.57 mL/min and 0.4275 mL/min for the small TFF) for 16 min to concentrate the virus and form the viral layer. Once the cells and virus were loaded, the TFF was connected to a T75 flask with 3 holes punched in the cap using sterilized forceps. The T75 flask was loaded with media for the reservoir (24 mL of RPMI + the 6 mL of viral loading solutions for the large TFF, 13 mL + 2 mL for the small TFF). The TFF and reservoir were then disconnected from the BSC pumps, sprayed down with 70% ethanol, and transferred to a sterile cell culture incubator (37 °C, 5% CO_2_). The tubing was integrated with peristaltic pumps within the incubators, which were then set to continuous operation feed and permeate flowrates to maintain the viral layer throughout the transduction (0.5 mL/min feed, 0.35 mL/min permeate for the large TFF; 0.1425 mL/min feed and 0.1 mL/min permeate for the small TFF). Cells were incubated in the TFF to transduce overnight for ∼20 hr.

After transduction, cells were removed from the TFF using flow, 10 mL/min feed and 1 mL/min permeate (reversed to push media into the TFF and lift cells off the HCM) for 10 min, with cell-laden media collected in the T75 reservoir. In the small TFF, flow rates were scaled down (2.85 mL/min feed and 0.285 mL/min reverse permeate) and the collection period was extended to 20 min. Collected cells were then washed with fresh media to remove hydrogel and cellular debris, and counted on the Countess cell counter (see section 2.10) to assess device cell viability (directly from the Countess instrument) and device recovery: 100 x (live cell count after transduction) / [(live cell count loaded, including 10% excess) – (live cell count remaining in loading conical tube)].

### 2.12 TFF Flow Cell Selection and CAR Transduction

CD3+ T-cells, previously frozen from hPBMC isolation as described in 2.5, were activated with TransAct for 3 days as described in 2.6. Following activation, 7.5 million CD3+ cells were resuspended in 3 mL of 1% FACS buffer in a 15 mL conical tube. Cells were then loaded into a small TFF with an anti-CD8 functionalized HCM (1.425 mL/min for 4 min, then both feed and permeate pumps at 1.425 mL/min and 1 mL/min respectively for 16 min). Immediately after loading, fresh buffer was pushed for 20 min through the feed and permeate (reversed) toward removing unbound cells (0.57 mL/min feed and 0.285 mL/min). Buffer was then replaced with media (RPMI w/50 IU/mL IL-2, 1.425 mL/min feed and 1 mL/min permeate for 15 min), and CAR virus (Vector Biomed, Gaithersburg MD) was loaded as before (described in 2.10) at an MOI of 0.5 based on the number of cells remaining in the TFF that was estimated from the effluent (initial 7.5 million cells subtracting cells remaining in the 15 mL conical after loading + unbound cells). An MOI of 0.5 was chosen since it corresponded with ∼20% transduction in static culture, enabling sufficient room for detectable transduction enhancement from the TFF. A detailed schematic of the process with relevant flow rates for each step can be seen in **Figure S1**.

After transduction, any remaining unbound cells were removed with flow using 0.57 mL/min feed + 0.285 mL/min reverse permeate for 20 min. HCM with selected cells then was harvested from the TFF, and the coating degraded under a cytocompatible dose of 365 nm light (5 mW/cm^2^) with three 30s intervals followed by PBS washes. Cells suspended in the PBS were then collected, gently rinsing the membrane with the cell suspension to enhance cell recovery, either analyzed immediately and/or allowed to rest for 3 days while incubating with TransAct for continued activation and expansion.

### 2.13 CAR Virus Transduction Characterization

To assess CAR virus transduction efficiency, cells were first washed twice with FACS buffer (300xg, 3 min). Cells were then incubated for 10min at room temperature with 50 μL of 24 μg/mL of CD19-Fc protein (R&D Biosystems, Minneapolis, MN). Cells were washed twice with FACS buffer (300xg, 3min) and then incubated with 100 μL of 7.5 μg/mL anti-human-Fc AF647 (Jackson ImmunoResearch, West Grove, PA) at 4°C for 20 min. Cells were then washed for the last time twice with FACS buffer (300xg, 3 min) and analyzed on a flow cytometer (ACEA NovoCyte, Agilent Technologies). Each received shipment of CAR virus (2 mL aliquots, Vector Biomed) was thawed and divided into 200 μL aliquots and assessed for transduction efficiency with activated primary CD3+ T-cells to determine a new functional titer after shipping and handling (200 μL in 96 well plate, 1×10^5^ CD3+ cells, 20 hr, MOI 1 based on manufacturer’s titer) utilizing the CAR+% and formula from literature.^44^ Values of determined functional titers are listed in Table S1.

### 2.14 Phenotype Characterization by Flow Cytometry

To assess CD4:CD8 ratios of T-cell populations during selection, cells were first washed twice with FACS buffer (300xg, 3 min). Cells were then incubated with 100 μL of 1:100 dilutions of AF700 anti-CD8 and Pe-Cy7 anti-CD4 for 30 min at 4°C. Cells were washed for the last time twice with FACS buffer (300xg, 3 min) and analyzed on a flow cytometer (ACEA NovoCyte, Agilent Technologies).

### 2.15 Imaging of Jurkats on TFF HCM by Confocal Microscopy

To visualize the cells, Jurkats were stained with 1 μM CellTracker Deep Red (ThermoFisher) in serum free RPMI 1640 with L-glutamine (Corning) at a working concentration of 1×10^7^ cells/mL for 15 min at 37 °C. They were then washed and resuspended to a density of 1×10^6^ cells/mL in complete RPMI and allowed to recover overnight in a T75 tissue culture treated polystyrene flask (Chemglass). CellTracker stained cells were loaded into the TFF following the same protocols for TFF flow cell transduction, only without the addition of lentivirus. Cells were then incubated in the TFF device overnight for 20 hr, the same as during transduction. Once the incubation period was over, instead of unloading the cells, the entire device with media and cells still inside was transferred to the BSC. The HCM with all media and cells intact was removed from the device, and sterile surgical scissors were used to cut 2 cm x 4 cm rectangular samples of the HCM. With sterile forceps, the HCM samples with live cells and media were transferred and flipped upside down onto 2-well Chambered Cover Glass (ThermoFisher). Images of the cells on the HCMs were then taken with a confocal microscope (Zeiss LSM 800, White Plains NY).

### 2.16 Full CAR T Manufacturing Process

HCMs were prepared and incubated with 10 μg/mL anti-CD3, 3.33 μg/mL anti-CD28, 3.33 μg/mL anti-OX40, and 3.33 μg/mL anti-41BB antibodies for a 3:1 concentration ratio of anti-CD3 to co-stimulatory ligands (referred to as All 3:1).^39^ Primary human pan CD3+ cells were first freshly isolated from human PBMCs (Lonza, 52-year-old black male, non-smoking) and transferred to functionalized HCMs in 6-well plate wells. The pan CD3+ cells were then activated for 3 days, where on the 3^rd^ day they were loaded into the TFF with an All 3:1 HCM and that was also loaded with CAR lentivirus (VectorBiomed) at an MOI of 2. Lentivirus was dosed at an MOI of 2 to achieve a high overall transduction efficiency in all samples, that would be comparable to clinical CAR T manufacturing. Cells were incubated with lentivirus for 2 days, then unloaded and transferred back to All 3:1 HCMs in 6-well plates for final expansion for 5 days. At the same time the TFF process was occurring, a fully static process was performed in parallel, with a portion of 3 day activated CD3+ cells transferred to 96-well plates with virus at an MOI 2 with 8 mm 3:1 HCM rounds in those wells (1×10^5^ cells/well). On days 3, 5, and 10 samples of cells were taken for analysis by flow cytometry (BC Cytoflex LX for CAR+%, BD FACSAria for everything else). CAR+% was assessed as described in 2.12. Activation, exhaustion, and memory phenotype were assessed using the following panel developed from Lopez Ruiz et. al^39^ (clones indicated in parentheses): CD25-BV711 (M-A251, 356138), CD45RA-BV605 (HI100, 304134), PD-1-BV650 (EH12.2H7, 329950), Cell Trace Violet (Thermofisher, C34557), CD62L-FITC (DREG-56, 304803), CD4-PE-Cy5 (OKT4, 317412), CD69-PE-Cy7 (FN50, 310912), CD45RO-PE (UCHL1, 304206), CD8-AF700 (SK1, 344724), CCR7-APC-Cy7 (G043H7, 353212), and Tim3-APC (A18087E, 364804). All samples in this panel were gated using single-color controls and FMOs (**Figure S2**).

### 2.17 Killing Assays with Raji Cells

Raji cells were stained with 1 μM CellTracker Deep Red (ThermoFisher) using the identical protocol to that for the Jurkats in 2.15. They were then seeded at 5×10^4^ cells/well in 96-well plates in 50 μL of high glucose RPMI (ATCC). CAR T-cells from the TFF and static processes, and “mock” CAR T-cells that were activated and expanded in static culture but not transduced, were then seeded at 2.5×10^4^ cell/well in 50 μL of the same media at an effector to target ratio of 1:2 seeded in triplicate. Controls of only Mock CAR T-cells and only Raji were also prepared in triplicate. 100 μL of media was added to top off the wells and the cells were co-cultured for 48 hr. Before and after the co-culture, images were taken on the confocal (LSM Zeiss 800). After the 48hr timepoint images all cells were removed from each well and prepared for flow cytometry. Cells were washed (2x, PBS, 200 μL 300xg) and stained with 1:500 Zombie Yellow (ThermoFisher) in PBS (100 μL) for 30min. They were then washed again, resuspended in FACS buffer (200 μL), and analyzed from a fixed acquired volume for all samples (180 μL) for live Raji cell counts (gating **Figure S3**). The percentage of lysed cells (% cytolysis) was assessed as 100 x (mean live Raji cell counts in the Raji-only controls – mean live Raji cell counts in co-culture wells) / (mean live Raji cell counts in the Raji-only controls).

### 2.18 HCM Permeability Assay

Pressure data were collected using sterile luer-lock pressure sensors included inline to the feed and permeate sides of the TFF, with measurements recorded by a PendoTech PressureMat system (PendoTech, Princeton, NJ) and transmitted via WiFi to a cloud-based data repository (Grafana Labs, New York, NY). Pressure data with cells in media loaded into the TFF were collected from transduction experiments at 50% cell coverage in the small and large TFFs under standard operating conditions. Pressure data with only PBS in the TFF were collected by preparing the TFF as described in 2.9 using PBS as the fluid and then moving the TFF to the incubator with a T75 reservoir filled with 15 or 30 mL (for small or large TFF) of PBS, with feed flowrates at 5 mL/min and permeate at 3.5 mL/min. Higher flowrates were used in the experiments with PBS to ensure pressure data fell within the limits of detection of the pressure sensors.

### 2.19 Theoretical and Fluorescence-Estimated VCN

Vector copy number and transduction percentage are connected by the Poisson distribution

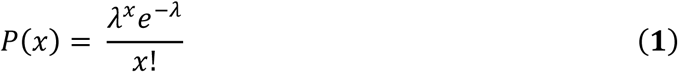

where *λ* is the average number of viral particles per cell (i.e., the VCN), x is the number of viral particles, and P(x) the probability of a cell receiving x viral particles.^11, 45–49^ The transduction percentage can be predicted from the VCN, and vice versa, by defining transduction percentage as one minus the probability of zero viral particles per cell.

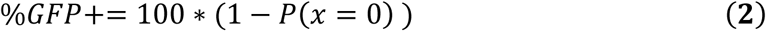

Substituting x = 0 into the Poisson equation we find

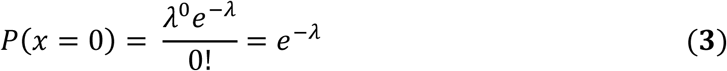

we can then derive a final expression that relates VCN to transduction.

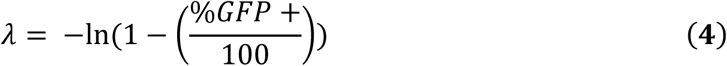

The resulting **equation** gives the “Theoretical VCN”, represented by *λ*.

To assess if the theoretical VCN was accurate, a VCN based on the mean fluorescence intensity (MFI) of the cell population was also calculated, called the “Fluorescence-Estimated VCN”. In this approach the linear relationship between singlets population MFI and VCN was used, which has been validated for multiple primary cells/cell lines including Jurkats.^50–53^ With this relationship, a linear regression was developed (**Figure S4**) between the vector copy number of Jurkats transduced in static culture (25% coverage) at increasing MOI (1, 5, and 15) and their singlets MFI (normalized to the singlets MFI of MOI 0), with the vector copy number determined from **eq. 4**. The linear regression was then interpolated using the normalized singlets MFIs of the static, spinfection, and TFF samples to determine their fluorescence-estimated VCN.

### 2.20 Statistics and Reproducibility

All data represent the mean plus or minus the standard deviation with the number of samples indicated as biological replicates “N” and technical replicates as “n”. Statistical comparisons were made with GraphPad Prism with p<0.05 being considered statistically significant. Specific statistical tests used are noted in the captions for associated data.

## 3. RESULTS AND DISCUSSION

### 3.1 Impact of Cell Coverage on Transduction and Viral Integrations per Cell Based on Transduction Method

In this work we investigated the potential of the TFF/HCM platform to integrate multiple CAR T-cell manufacturing operations leveraging flow-enhanced mass transport and engineered cell–material interfaces to improve transduction efficiency, enable selective T-cell enrichment, and modulate cell phenotype and function. We first examined the effects of cell density within the TFF for enhancing transduction efficiency. Increasing cell density in static transduction and in microfluidic devices has been shown to enhance transduction efficiency.^11, 40^ However, a notable limitation of these studies is the use of polybrene, a charged polymer for transduction enhancement that cannot be used in the fabrication of a clinical product such as cell therapies due to its toxicity.^54^ Further, spinfection is a commonly used approach for concentrating viral particles and cells using centrifugation during autologous cell therapy manufacturing, although the relationship between transduction efficiency and cell density remains unknown. We hypothesized that transduction efficiency in the TFF would increase with increasing cell density without the addition of transduction enhancers like polybrene. Additionally, we sought to characterize the relationship between cell density and transduction efficiency in static transduction and spinfection without polybrene to assess the relative importance of cell density in the three methods.

To assess the impact of cell coverage on transduction in the TFF a GFP lentiviral vector was used to infect a model T-cell line. Cells were loaded into the TFF device at different cell densities, reported as the percentage of area the cells cover in 2D relative to the active area of the HCM (**Figure S5**, 10% and 50% coverage). Virus was added proportionally at MOI of 1. Cells and virus were incubated together in the TFF for 20hr (**Figure 2a**), a time frame consistent with ∼3 viral half-lives and within the range of incubation times used for transduction in industrial processes,^55^ with GFP expression assessed using flow cytometry after device unloading. This time point also had been previously shown to capture peak transduction with this model lentivirus, as prior data from both our lab and the manufacturer indicate that the fluorescence intensity of the cell population decreases over time and that differences in proliferation rates between transduced and non-transduced cells lead to dilution of the transduced population.^38^

**Figure 2.**
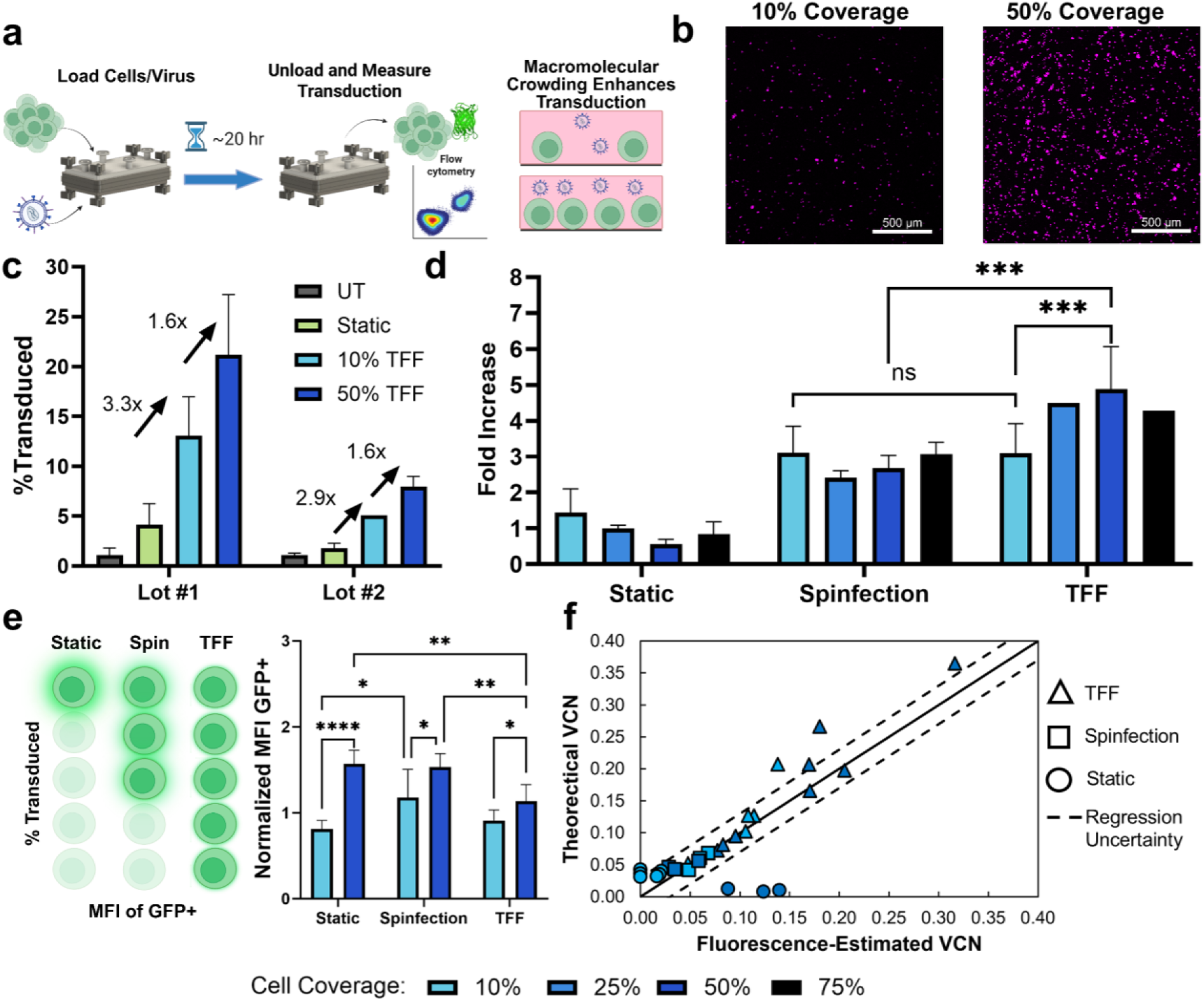
(a) Process for analysis of viral transduction of model human T cells (Jurkats) with GFP lentivirus and molecular crowding hypothesis. (b) Confocal tile scans of cells loaded onto the HCM surface using the TFF. (c) Percentage of cells transduced under two different batches of GFP lentivirus (Lot #1 and Lot #2) for different conditions – Untreated (UT, Lot #1; N=26, Lot #2 N=12) and Static controls (Lot #1; N=32, Lot #2 N=12), 10% (Lot #1; N=4, Lot#2; N=1) or 50% (Lot#1; N=5, Lot#2; N=3) cell coverage within HCM/TFF. (d) Combined transduction data with Static (10%/25%/75%; N=6, 50%; N=3), Spinfection (All N=3), or HCM/TFF (25%/75%; N=1, 10%; N=5, 50%; N=8) transduction methods with different levels of cell coverage of the surface. Data are normalized to 25% static control (same as Static in 2c) to account for virus lot to lot variability in transduction %. Not all statistical differences are shown; differences not shown are in Table S3. (e) Schematic showing hypothesis that TFF transduction will reduce transduced cell MFI (mean fluorescence intensity), which is correlated to viral integrations/transduced cell, while also increasing the percentage of transduced cells. Data of normalized MFI of GFP+ of 10% versus 50% coverage in static (10%; N=6, 50%; N=3), spinfection (All N=3), and TFF/HCM (10%; N=5, 50%; N=8). (f) Parity plot comparing theoretical VCN, as determined by Poisson equation and transduction percentage (Eq. 4), versus a fluorescence-estimated VCN, as determined by singlets MFI and the interpolation of **Figure S4**. The dotted lines show the propagated error for the normality line derived from the least squares linear regression in **Figure S4**. Dotted line is error propagated slope and intercept error from linear regression in **Figure S4**. Panel (a) and (e) created with BioRender.com. Data shown on bar graphs represent mean +/− standard deviation. Statistical significance was determined using a two-way ANOVA with Tukey’s multiple comparisons tests. *p< 0.05, **p<0.01 and ****p< 0.0001.

To confirm that loading more cells into the TFF corresponded with increased cell coverage on the HCM surface, Jurkats were stained with a CellTracker dye (Deep Red) and loaded into the TFF for imaging. HCMs laden with cells were then removed from the TFF and imaged with a confocal microscope. We observed qualitative increases in the density of retained cells from 10% and 50% (**Figure 2b**). Quantification of cell count through image analysis showed an increase in cells per area of 4, close to the 5-fold difference in cell loading density (Table S2). Furthermore, increased cell clustering was observed at the higher loading density, which is expected and desirable given Jurkat/T-cell propensities to self-aggregate under growth conditions.^56^

After confirming that higher loading densities led to higher cell coverage on the HCM, we next compared the transduction efficiency at these two levels. Transduction efficiency, determined by gating percentage of GFP+ cell relative to an untreated control (UT), was compared across three conditions: (1) static control (1×10^5^ cells in 200 μL in a 96-well plate), (2) TFF with 10% coverage (10M cells), and (3) TFF with 50% coverage (50M cells), all at an MOI of 1. At 10% coverage, the TFF yielded a 3-fold increase in transduction efficiency relative to static, consistent with our prior findings^38^ (**Figure 2c**). Notably, increasing to 50% coverage further enhanced transduction efficiency by an additional ∼1.7 fold, resulting in an overall ∼5-fold improvement relative to static (**Figure 2c**). These fold changes in transduction for TFF relative to static were consistently observed, including for two different lots of the model lentiviral vector that exhibited different baseline transduction efficiencies. Hence, the greater enhancement at 50% coverage compared to the 10% coverage supports our hypothesis that increased cell coverage boosts TFF transduction, which we speculate is in part due to improved mass action kinetics.^11^

To further gain knowledge on the effect of cell density, we tested 2 more conditions – 25% and 75% coverage – and compared them to static and spinfection controls at the same respective cell densities (10%, 25%, 50% or 75%). To account for the differences in the virus lots, all the data were normalized to the 25% coverage static control (**Figure S6**). Comparing across the different cell densities (**Figure 2d**), there were no significant differences in transduction amongst the static controls and amongst the spinfection controls. In contrast, the TFF showed clear differences between different densities, even at 25% coverage. Transduction efficiency increased ∼1.5 fold for 25% relative to 10% coverage, and this enhancement was sustained and slightly increased at 50% and 75% coverage (**Figure 2d**). Based on these observations, we speculate that the transduction environment in the TFF fully overcomes any transport limitations between 10% and 25% coverage, and the reaction becomes rate limited by processes post viral binding, such as RNA internalization, reverse transcription, nuclear transport, and integration. For many cell types, these processes operate on the scale of hours, sometimes even days.^57, 58^ In contrast, in the highly concentrated milieu of the TFF at high cell density a lentiviral particle needs only to travel on the order of a few cell diameters (∼10-100 μm) to bind its target, which Fickian diffusion tells us should occur on the order of seconds to minutes for particles of the lentiviral size (∼100 nm).

An important aspect of cell therapy quality is the average number of viral integrations per cell for the cell product (i.e., vector copy number, VCN), where the cell product includes a mix of transduced and non-transduced cells. The FDA recommends controlling VCN and the average number of viral integrations per transduced cell with its specification guided by a product-specific risk assessment, where a VCN < 5 for CAR T cells often is used commercially because high levels of viral vector integration can contribute to cell tumorigenicity.^59, 60^ Therefore, a lower and consistent VCN through the cell population is desirable for effective cell therapy products. We hypothesized that transduction in the TFF device would reduce VCN by facilitating a more even distribution of virus particles per cell. To test this hypothesis, we examined mean fluorescence intensity (MFI) of the transduced cell population, which directly correlates with the number of viral integrations per transduced cell.^61, 62^ To account for measurements taken on different days, the MFI of GFP+ population was normalized to the 25% coverage static GFP+ MFI, which was present across experiments. We expected to observe a reduced MFI of GFP+ cells in the TFF device relative to controls, even as overall transduction percentage was increased (**Figure 2e**). All transduction methods (static, spinfection, and TFF) had a higher MFI of GFP+ population with increased cell density, suggesting more repeat infections of the same cells even in the TFF condition. In contrast, at 50% coverage, the MFI of GFP+ population for the TFF condition was significantly lower than that of both static and spinfection (∼30% reduction), consistent with fewer viral integrations per transduced cell and suggesting more efficient distribution of virus amongst cells with the effect most detectable at high cell densities (e.g., 50% coverage). This achievement is further notable given that the TFF enhanced transduction relative to both methods (**Figure 2d**).

To complement **Figure 2e**, we sought to estimate the VCN of the different methods (static, spinfection, and TFF) at different cell densities (10% and 50%) and compare against a theoretical VCN derived from the Poisson distribution (**eq. 1-4** in section 2.19). The Poisson distribution has been shown to be a reliable predictor of static transduction and VCN from lentiviral transduction in multiple types of cells (hematopoietic stem cells, luminal epithelial and myoepithelial cells), but it was unclear if this relationship would hold for TFF transduction and spinfection.^51, 62^ To estimate the VCN in our experiments, we once again used the relationship between mean fluorescence and VCN, this time looking at the MFI of the whole singlets population and generating a linear regression between Jurkats transduced in static at different MOIs and their Poisson VCN (**Figure S4**, methods described in 2.19). We then used the singlets MFI of cells transduced by the three methods at 10% and 50% coverage to interpolate the VCN from this regression, referred to herein as the fluorescence-estimated VCN. This was then compared to the Poisson VCN for these samples determined by just their transduction efficiency and **eq. 4**, referred to as the theoretical VCN.

Theoretical versus fluorescence-estimated VCNs for transduction methods and cell coverages were plotted on a parity plot (**Figure 2f**). The solid line of normality flanked by the dashed error lines represents the region of equivalence between the two values within regression uncertainty. Static and spinfection data generally fall within this region, demonstrating good agreement between the theoretical and fluorescence-estimated VCN and supporting validity of the analysis. Note that the 50% cell coverage static condition deviates from this trend, potentially owing to cell or viral vector aggregation that limited mass transfer and thereby transduction.^55, 63^ Importantly, the TFF conditions deviate from this trend in an interesting way: increasing cell density decreases the fluorescence-estimated VCN relative to theoretical (**Figure 2f**), while also increasing the transduction efficiency (**Figure 2d**). While there is variability from run to run, higher cell densities are associated with a lower fluorescence-estimated VCN relative to theoretical. This trend towards lower VCN at higher TFF densities corroborates the results of **Figure 2e**, since VCN has a linear relationship with the average transduced cell viral integrations (**eq. 5**).^64^ Theoretical and fluorescence-estimated VCN assume the same transduction efficiency, therefore the average viral integrations per transduced cell must be lower in those TFF runs to account for the lower fluorescence-estimated VCN relative to theoretical.

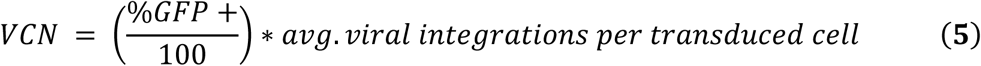

Overall, these data support the relevance of the TFF for enhancing transduction efficiency while reducing VCN, with the potential for enhancing product quality and efficacy while reducing manufacturing costs.

### 3.2 Transduction Enhancement Can Be Scaled with TFF Surface Area

We next wanted to assess if this enhancement was retained upon scaling. Our studies in the TFF operate just under clinical scale, with autologous CAR T-cell manufacturing cell counts ranging around 10^7^ – 10^9^, while allogeneic cell therapies manufacturing cell counts range from 10^11^ – 10^14^.^65, 66^ Demonstrating scalability of the TFF enhancement in product quality across different active areas would enable designs for a given process. To assess TFF’s scalability, a TFF with a smaller active area of 23 cm^2^ (small TFF) was designed by MilliporeSigma. The change in active area is depicted in **Figure 3a**, where an original active area of 81 cm^2^ (large TFF) was used to obtain the data in **Figure 2**. Importantly, 10% coverage of the HCM changed from 10M cells to 2.85M cells, where scale-down affords a greater capacity for replication. Similarly, for the 50% coverage, 50M in the large TFF is equivalent to 14.25M in the small TFF (**Figure 3b**). This scaling also applied to the flow rates, which were scaled down by a factor of 0.285 to match the superficial crossflow and permeate velocities across both devices.

**Figure 3.**
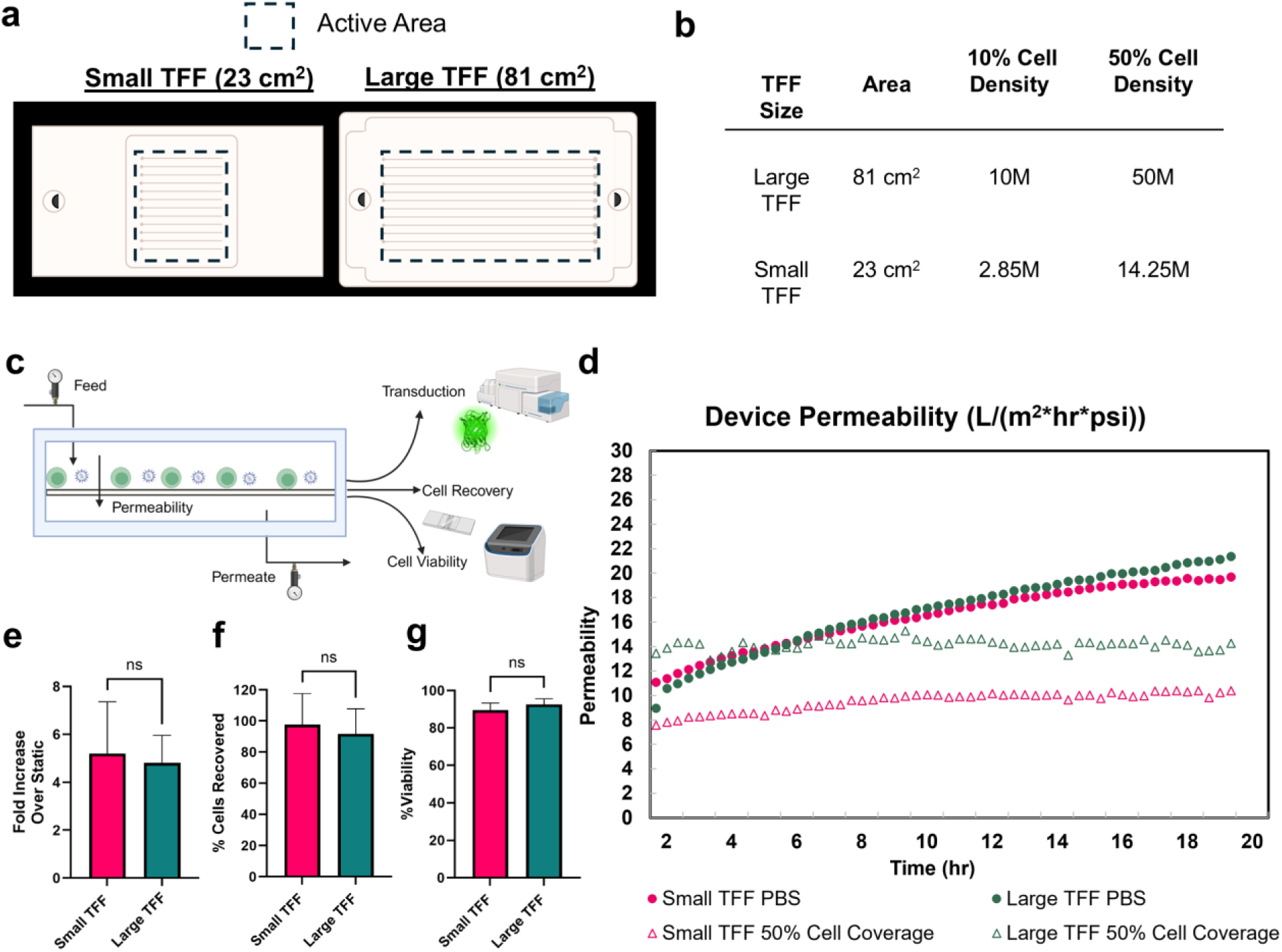
(a) Representation of the active area for the small and large TFF devices (not to scale). (b) Table comparing active areas and scaled cell densities for 10% and 50% coverage of small and large TFFs (c) Schematic highlighting TFF device key quality attributes that should be maintained during process scaling. Created with Biorender. (d) Membrane permeability over time for small and large TFFs either loaded with cells (50% coverage) or only PBS (N=2 for each condition). Error bars in **Figure S7**. (e) Comparison of lentiviral transduction (fold increase relative to static control) at 50% cell coverage and MOI of 1 between the larger and small TFFs (small N=3, large N=8). (f) Comparison of % cell recovery at unload after 20 hr transduction between small and large TFF at 50% cell coverage (small N=3, large N=8). (g) Comparison of cell viability after 20hr transduction between small and large TFFs (small N=3, large N=8). Panel (a) and (c) created with BioRender.com. *p< 0.05, **p<0.01 and ****p< 0.0001. Statistical significance was determined using a two-tailed unpaired t-test. Standard deviations shown on all graphs.

To assess the success of scaling, we measured 4 critical quality attributes that must be maintained in scaling the system: (1) membrane permeability, (2) transduction enhancement relative to static transduction, (3) cell recovery, and (4) cell viability (**Figure 3c**). Hence, we first evaluated membrane permeability of the two TFFs, with and without cells. Membrane permeability is a measurement of the HCM’s hydraulic resistance. Permeability was determined by dividing the permeate flowrate by the active area and the transmembrane pressure (TMP).

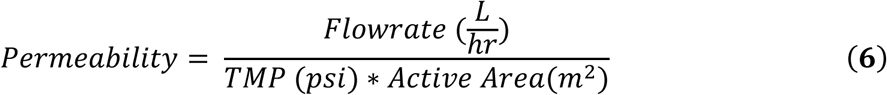

Transmembrane pressure was measured by the difference between the average feed side pressure and permeate pressure

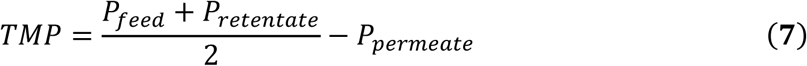

with the retentate pressure assumed to be at ambient (psig = 0; in studies where it was measured it was found to be less than 0.03 psig).

With PBS, little difference in permeability is observed over time, and both the large and small TFF show an increase in permeability as the experiment progresses until plateauing around 20 L/(m^2^ *hr *psi). Similar PBS permeabilities suggest that the superficial velocities across the membrane are similar at the scaled flowrates (5 and 1.425 mL/min feed; 3.5 and 1 mL/min permeate, respectively for large versus small TFFs), which is critical for ensuring the layers of the viral vector in both devices are also similar during transduction. Additionally, the increase in permeability over time suggests that the HCM may be changing over the course of the experiment. We speculate that this change may result from changes in the HCM swelling, which is initially equilibrated at room temperature and swells under incubation conditions (e.g., 37 °C), thereby increasing the hydrogel mesh size and reducing flow resistance.^67^ Similar trends in permeability are observed with Jurkats at 50% coverage over time for both the large and small TFFs (50% coverage with flowrates of 0.5 and 0.1425 mL/min feed, 0.35 and 0.1 mL/min permeate), further supporting process scalability.

There are a few differences between the data with cells versus no cells. The cell-containing conditions do not show as much of an increase in permeability over time, where changes in permeability due to cells being on the HCM may outweigh any effects of HCM swelling. Additionally, the plateau values of the cell-containing TFFs are lower than their PBS counterparts, likely due to the cells reducing flow through the HCM. Note that the small TFF operates at the lower limit of detection for the pressure sensors and of pump flow rate control, leading to some variability in the permeability measured. Overall, the data from **Figure 3d** support that the permeability across the HCM is the same when scaled between the small and large TFFs.

We then sought to evaluate whether the small TFF would enhance transduction and enable comparable cell recovery and viability to the large TFF (**Figure 3e-g**). Transduction was tested at 50% coverage in both TFFs, with virus dosed at an MOI of 1. All flow rates, including the cell and virus loading flow rates, transduced cell unloading flow rates, and loading volumes were scaled by a factor 0.285 while considering any operational logistics (e.g., sufficient volume in media reservoir). We then evaluated the fold increase relative to static in **Figure 3e**.

Importantly, across 3 different experiments with the same 50% coverage and MOI of 1, the small TFF was able to replicate the same ∼4.5−5-fold increase in transduction relative to static as the large TFF. Cell recovery was also comparable between the small and larger TFF, around 98% for the small TFF and 92% for the large TFF (**Figure 3f**). Viability of the cells recovered, shown in **Figure 3g**, was also comparable between devices, around 90% for the small TFF and 93% for the large TFF.

Combined, these data suggest that the small TFF performs similarly to the large TFF in the critical quality attributes of membrane permeability, transduction enhancement, and cell recovery and viability. These observations support that use of TFF and HCMs for transduction is scalable across TFFs of different membrane active areas with commensurate adjustments of flow rates, loading volumes, and processing parameters (e.g., loading/unloading times), with the potential for tailoring the device scale to match cell therapy manufacturing needs.

### 3.3 HCM Functionalization Enables Selective Phenotype Enrichment in Concert with Enhanced Transduction

Enrichment of subpopulations is valuable in cell therapies, and the TFF/HCM platform has the potential to streamline the enrichment process by harnessing the combination of flow and hydrogel-coating functionalization. In particular, the ratio of cytotoxic T-cells (CD8+) to helper T-cells (CD4+) has proven to be a critical driver of therapeutic efficacy during CAR T treatments. Literature suggests that populations with a lower CD4+/CD8+ ratios, especially around ratios of 1:1, have conferred the greatest CAR T-cell effectiveness *in vivo*.^24–27^ However, for healthy individuals, CD8+ T-cells constitute only ∼30% of pan CD3+ cells isolated from PBMCs. Hence, we decided to focus on their enrichment. Both negative and positive selection for CD8+ cells were tested in pilot experiments: examining the effluent from the TFF, 23% purity was achieved through negative selection (anti-CD4 functionalized HCM), whereas we estimated that 60% purity was achieved through positive selection (anti-CD8 functionalized HCM) (**Figure S8**). Hence, we proceeded with honing the positive selection workflow with the anti-CD8 functionalized HCM. Positive selection required a mechanism beyond flow rate adjustments for releasing the strongly attached, selected cells from the HCM. To address this, we leveraged the photodegradability of PEGdiPDA, removing the HCM from the TFF after selection and irradiating the HCM to degrade the coating and release the cells (**Figure 4A**).^68^

**Figure 4.**
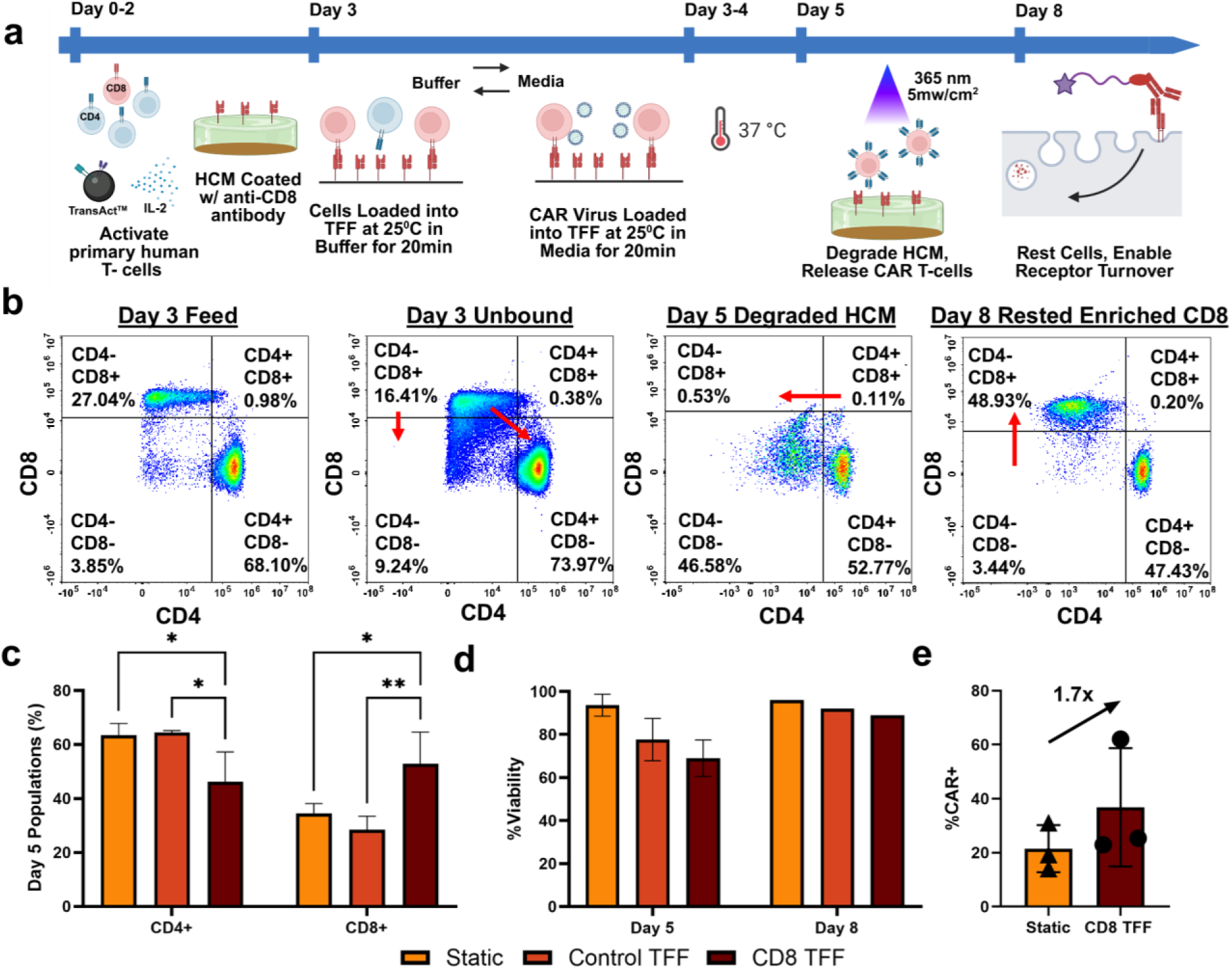
(a) Experimental timeline for the CD8 enrichment and CAR transduction of human pan CD3+ T-cells with the anti-CD8 TFF/HCM platform. (b) Flow cytometry data showing the enrichment of CD4+ cells in the effluent on day 3, the enrichment of CD4-/CD8- cells on day 5 after degradation of the hydrogel, and the recovery of the CD8+ expression in the CD4-/CD8- from day 5 on day 8 after receptor turnover. (c) Comparison of CD4 and CD8 populations amongst the anti-CD8 selection TFF/HCM (CD8 TFF), nonfunctionalized TFF/HCM (Control TFF), and static culture (Static) on day 5 (N=3). (d) Comparison of cell viabilities for anti-CD8 selection TFF/HCM (CD8 TFF), nonfunctionalized TFF/HCM (Control TFF), and static culture (Static) on day 5 (N=3) and day 8 (N=1). (e) Comparison of the CAR+% in the anti-CD8 selection TFF/HCM (CD8 TFF) and static on day 5 (N=3). Panel (a) created with BioRender.com. *p< 0.05, **p<0.01 and ****p< 0.0001. Statistical significance was determined using a one-way ANOVA with Tukey comparison test in (c) and two-tailed unpaired t-test in (e). Standard deviations shown on all graphs.

Initial testing of this approach with same-day capture and release on an anti-CD8 functionalized HCM proved unsuccessful, with only ∼1.4×10^4^ cells recovered (∼ 1%) and no sign of CD8 enrichment after staining (**Figure S9**). We hypothesized that the degradation components at the top surface of the HCM absorbed light, slowing degradation of the hydrogel that remained underneath that solubilized layer, a phenomenon observed in previous erosion studies of optically thick (≧ 100 μm) versions of these gels.^69^ Further, we speculated that insufficient time was allowed for discrimination between CD8-specific and non-specific binding of cells to the HCM (40 min in this pilot), an issue observed with this hydrogel system in previous cell capture studies.^68^ To address this, we shifted from irradiating gels for 90 s followed by a single wash to 30 s increments with washing in between to remove degraded components, leading to a marked improvement in coating degradation after 2 degradation/wash cycles (**Figure S10**). Secondly, cells were also given more time to interact with the ligands. In lieu of trialing different timepoints with the potential of lengthening processing times, CD8 selection was integrated alongside transduction with the CAR lentivirus, which in most CAR T manufacturing processes is typically 24-72 hr.^55, 70, 71^ Here, we chose an intermediate 48 hr.

The final process for CD8 selection + transduction is overviewed in **Figure 4a**. First, isolated CD3+ primary human T-cells were activated for 3 days with TransAct, to ensure T-cell activation and susceptibility to lentiviral transduction.^72^ On day 3, primary CD3+ T-cells were counted and resuspended in PBS with 1% FBS to maintain cell viability throughout selection based on other immune cell capture protocols,^73–75^ and 7.5 million CD3+ cells were loaded into the TFF with anti-CD8 functionalized HCM. Immediately after loading, fresh buffer was pushed through the feed and permeate (reversed) toward removing unbound cells. Buffer was then replaced with media and virus was loaded as before at an MOI of 0.5 based on the number of cells remaining in the TFF that was estimated from the effluent. The initial loading density was set at 7.5 million anticipating that at least 2-4 million cells would remain after the “unbound cell” removal step, where 2 million cells separately had been observed to be the minimum cell density at which primary T-cells could survive and potentially grow inside the TFF (**Figure S11**). An MOI of 0.5 was chosen since it achieved ∼20% transduction efficiency in static, leaving room for detectable TFF-based transduction enhancement. After the 48 hr transduction, unbound cells were removed a second time. The HCM with selected cells then was harvested from the TFF and the coating degraded under 365 nm light using three 30 s intervals followed by PBS washes. Cells suspended in the PBS were then collected, gently rinsing the membrane with the cell suspension toward enhancing cell recovery, and allowed to rest for 3 days while incubating with TransAct for continued activation and expansion. We hypothesized that this resting period would allow receptor turnover and clearance of the anti-CD8 antibody (**Figure 4a**).

CD4/CD8 ratios were assessed before loading into the TFF, after removal of the unbound cell fraction (day 3), after degradation of the HCM (day 5), and after resting the HCM-selected and harvested cells for 3 days (day 8). In **Figure 4b**, representative flow cytometry plots for the CD4/CD8 ratios showed signs of CD8 enrichment at each step. On day 3, we observed a clear enrichment of CD4+ T-cells and depletion of CD8+ T-cells in the unbound population relative to the initial population, suggesting capture of of the CD8 subpopulation on the hydrogel, and day 5 further reinforces this with a depletion of CD4+ T-cells from the hydrogel. Note that on day 5, the population was observed to have ∼50% CD4-/CD8-, which we hypothesized to be the CD8 subpopulation with the receptors covered by anti-CD8 antbodies present in the degraded hydrogel. The recovery of CD8 staining by day 8 is consistent with receptor turnover and/or clearance of bound antibody and supports this hypothesis. Day 3 also showed an increase in CD4-/CD8- cells in the unbound fraction, which does suggest that some CD8+ cells that intereacted with the anti-CD8 functionalized HCM may be ‘ripped’ from the hydrogel due to shear forces under flow.

The process in **Figure 4a** was repeated 2 more times with benchmarking against static culture and non-functionalized TFF controls. In **Figure 4c**, we can see that, comparing the CD4/CD8 ratios on day 5, the anti-CD8 TFF/HCM combination enriches the final CD8 population by ∼20-30% on average and decreases the CD4 population by the same margin (**Figure 4b**). This achieves a final ratio of 1:1, an ideal ratio for a CAR T product. Viability of the T-cells was also assessed on both day 5 and day 8 to probe if the 365 nm light and TFF had any impact on cell health. In **Figure 4d** we can see that both the control TFF and the CD8 TFF have lower average viability on day 5, ∼75-80% for the control and 60-70% for the CD8 relative to 90% for static. However, by day 8 the viability recovers, reaching ∼90% for all 3 conditions. Additionally, all 3 conditions had similar fold growth over the period (**Figure S12**), suggesting no diminishment in proliferative activity caused by the TFF or light. Lastly, we assessed transduction percentage with the CAR lentivirus, shown for day 5 in **Figure 4e**. At the cell density of 2-3 million cells retained in the small TFF after removal of the unbound cells, we would anticipate a 3-fold increase in transduction efficiency over static based on the GFP lentivirus studies. For the CD8 TFF device versus static, we found on average 1.7-fold increase in transduction efficiency with some variability between runs, potentially reflecting inherent heterogeneity amongst primary T-cell populations and sensitivity to differences in selection conditions. All that considered, across 3 runs, CAR+% ranged from equal to 2−3-fold higher in samples isolated from the CD8 TFF compared to static.

One limitation of this process, however, is the limited cell capture capacity of the HCM. Across 3 experiments, the anti-CD8 functionalized HCM could only hold 237 ± 34 x10^3^ on a 23 cm^2^ active area, around 103 cells/mm^2^, which to get a relevant amount of cells for autologous CAR T-cell manufacturing (∼100 million) would require a ∼1 m^2^ hydrogel coated membrane. While TFFs can be designed to have active areas of multiple square meters, ∼1 m^2^ is large for a single use instrument for one patient. Notably, 103 cells/mm^2^ is more than twice the cell capture density previously reported for rare cell capture with this same hydrogel formulation in a microfluidic device, suggesting that the permeate flow component of the TFF may increase cell interactions with the functional ligands on the surface with opportunities for further optimization.^68^

### 3.4 Integration of TFF and HCMs into a Complete CAR T Manufacturing Process

Having shown the utility of TFFs and HCMs in individual or tandem unit operations within the CAR T-cell manufacturing workflow, we aimed to create a fully integrated process utilizing the features of the HCM and TFF technologies (**Figure 5a**). Primary human pan CD3+ cells were first freshly isolated from human PBMCs using magnetic activated cell sorting (MACs) and transferred to HCMs functionalized with anti-CD3, anti-CD28, anti-OX40, and anti-41BB antibodies in a 3:1 ratio of anti-CD3 to co-stimulatory ligands (referred to as All 3:1), an optimized composition that we previously established to be effective for T-cell activation.^39^ The pan CD3+ cells were activated on the HCM for 3 days in static culture undisturbed, to facilitate cell-cell and cell-ligand interactions, and then loaded into the TFF for 2 days with an All 3:1-functionalized HCM for continued activation and transduction with CAR lentivirus. Lentivirus was dosed at an MOI of 2 to achieve a sufficiently high overall transduction efficiency in all samples to be comparable to clinical CAR T manufacturing.^55^ Cells were unloaded and transferred back to All 3:1 HCMs in static culture for final expansion over 5 days, for a total ∼ 10-day process, consistent with processes used commercially. Cell phenotypes were assessed at timepoints throughout this process, and after the final expansion step, the efficacy of the resulting CAR T-cell product was examined within an *in vitro* co-culture model to evaluate cancer cell cytolysis.

**Figure 5.**
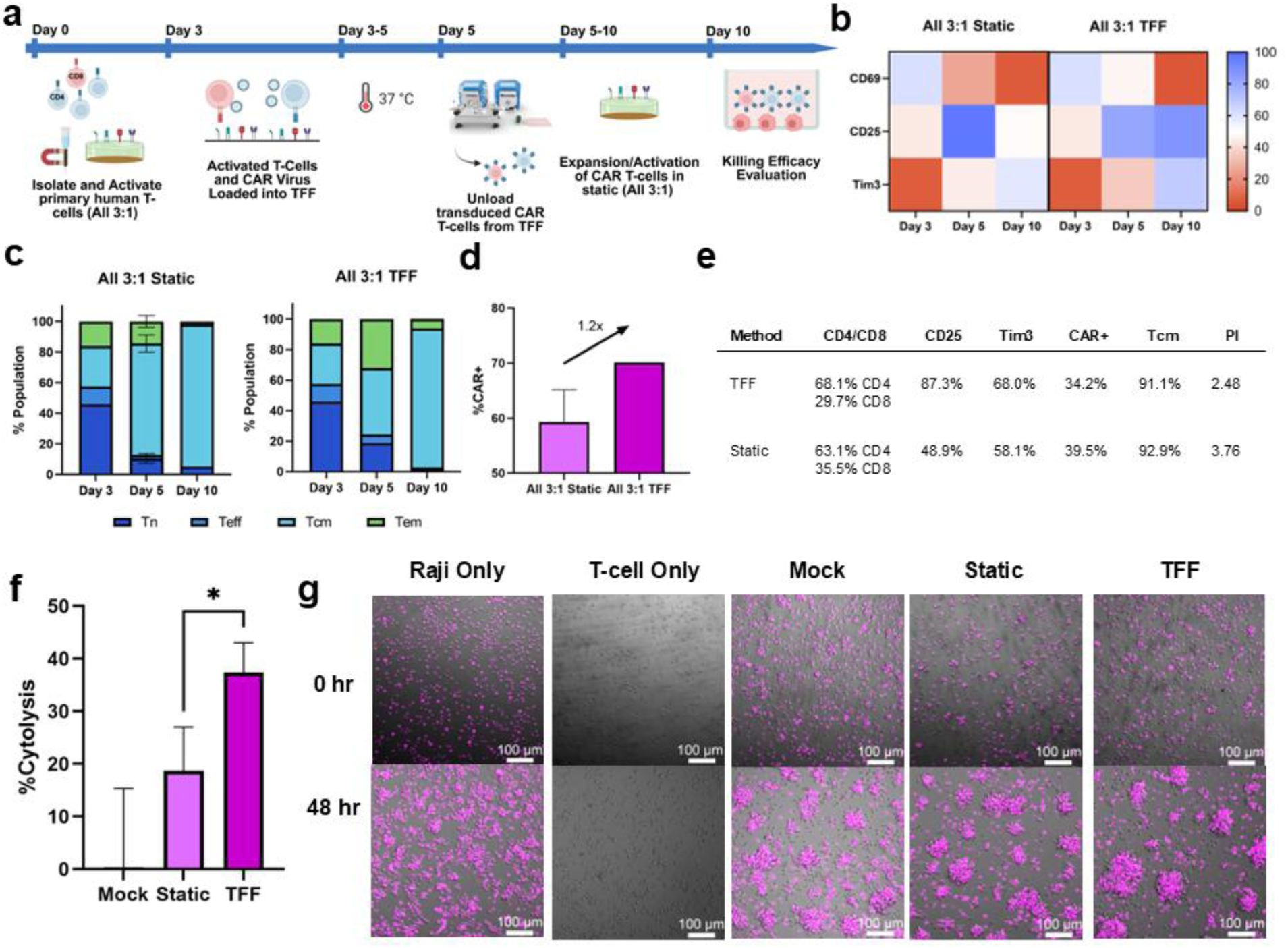
(a) Schematic showing integrated process for CAR T manufacturing. Phenotype data obtained with flow cytometry for static process (All 3:1 HCM in static culture) versus integrated processing steps (All 3:1 HCM in TFF). (b) Heatmap of phenotypic markers for CAR T-cells produced by each process, showing activation (CD69, CD25) and exhaustion (Tim3) markers of both processes over time. (c) Bar graphs showing phenotype (Naïve, Central Memory, Effector Memory, Effector) over time between processes. (d) Transduction (MOI 2) as assessed by flow cytometry upon unloading from the device on day 5. (e) Key CAR T product properties upon expansion (day 10 end point for the integrated process). (f) Killing efficacy as quantitatively assessed with percent cytolysis of Raji cells at 48 hr of co-culture with CAR T-cells (1:2 E/T): static process, integrated TFF process, and mock (non-transduced T-cells from the same donor activated under the same conditions as static) (n=3, mean +/− standard deviation). (g) Representative images showing target Raji cells (labeled with fluorescent cell tracker far red) and T-cells (brightfield only) for visualization and counting and quantification via flow cytometry. All data are representative of one production run. Panel (a) created with BioRender.com. *p< 0.05, **p<0.01, and ****p< 0.0001. Statistical significance was determined using a one-way ANOVA with Tukey comparison test.

First, to help assess the quality of CAR T-cells produced through this process, activation (CD69, CD25) and exhaustion (Tim3) markers were evaluated at day 3, day 5, and day 10 for the integrated process, described above, in comparison to a static process, where transduction was performed in a well plate with the All 3:1 HCM (**Figure 5b**). CD69, type II C-lectin receptor, is considered an early marker of activation in T-cells, while CD25, the α-subunit of the IL-2 receptor, is considered a mid/late-stage marker of T-cell activation.^39, 76^ In both processes, CD69 peaked at day 3 and decreased over time, as expected for T-cell activation. CD25 increased through day 5 in both processes. Additionally, the CD69 and CD25 expression on day 5 were much lower and higher, respectively, for the static condition compared to the TFF conditions, suggesting the 2-day incubation in the TFF may have slowed the overall progression of T-cell activation. Consistent with this observation, by day 10, high CD25 expression persisted within the TFF process but had decreased in the static process. Both *in vitro* and *in vivo* CD25 have been observed to peak multiple days after initial antigen stimulation, with decreased expression at the later stages of T-cell activation. Additionally, we examined expression of Tim3, T-cell immunoglobulin and mucin domain-containing protein 3 that is considered a marker of T-cell exhaustion.^77^ High Tim3 expression has been directly linked to immunosuppression and decreased T-cell/CAR T-cell function in cancer microenvironments.^78^ While Tim3 expression levels were close to zero at the start of both processes, Tim3 expression gradually increased, with similar levels in both processes at day 5 and day 10.

Memory phenotype distribution of the CAR T-cells also is important to CAR T-cell quality. Memory phenotypes were assessed by CD62L (i.e., L-selectin) and CD45RO expression, which could be gated against one another to assess 4 phenotypes: (1) Naïve T-cells (Tn) as CD62Lhi CD45ROlo, (2) Effector T-cells (Teff) as CD62Llo CD45ROlo, (3) Central Memory (Tcm) as CD62Lhi CD45ROhi, and (4) Effector Memory (Tem) as CD62Llo CD45ROhi.^39^ Generally, T-cell activation progresses from Naïve, to Central Memory, to Effector Memory, to Effector, although this is not believed to always be linear.^30^ As a T-cell differentiates, it gains enhanced cytotoxicity, though at the cost of self-renewal and proliferative abilities. While cytotoxicity is important, studies have revealed that less differentiated cells, particularly central memory (Tcm) with enhanced proliferative capabilities, confer superior anti-tumor effects clinically.^79^ In both the static and TFF processes we observe mostly naïve T-cells at day 3, with some memory phenotypes emerging (**Figure 5c**). By day 5, the static process has more central memory T-cells than the TFF process, consistent with the activation data (**Figure 5b**) and indicating a slower differentiation rate for T-cells in the TFF that directly relates to activation rate. On day 10, both the static and TFF processes have reached a uniform phenotype distribution, both >90% central memory that is ideal for a CAR T-cell product. Taken together, while the TFF process may have a slower differentiation rate, the TFF process does not alter the final phenotypic profile and has the potential to enhance product quality through increased transduction.

Transduction efficiency is another critical attribute of CAR T-cell product quality and provides an additional basis for comparing the static and TFF processes. In previous experiments, the TFF enhanced transduction with GFP lentivirus and with CAR lentivirus during *in situ* transduction of the selected T-cell population (**Figure 2 and 4**). In the integrated process, transduction measured on day 5, immediately after unloading, was approximately 20% higher in the TFF process than in the static process (**Figure 5d**). This enhancement is lower than observed in our previous studies noted above, which we speculate may arise from differences in viral half-life and/or particle aggregation between the different viral vectors (model GFP lentivirus versus CAR lentivirus) in addition to consideration of the effects of the integrated process and inherent variance in primary human T cells.^80, 81^ The integrated process was performed at a MOI of 2, which is within the range relevant to CAR T manufacturing. As commercial processes often use MOIs ranging from 1 to 20, and sometimes even higher, opportunities for future studies include process-specific TFF/HCM integration and optimization for maximizing transduction efficiency.^19, 21, 55, 72, 82^

We also probed the CD4/CD8 ratio, CAR+%, and proliferation index (PI) at day 10 as a final assessment for assessing a range of critical quality attributes (**Figure 5e**). Overall, similar product quality was achieved with both the static and TFF processes, including indicators such as final CD4/CD8 ratio, Tim3%, CAR+%, and Tcm%. Cells from both the TFF and static processes also had PIs greater than 1, indicating retention of proliferative capacity. Additionally, the CAR+% decreased from day 5 to day 10 for both static and TFF processes, likely due to greater proliferation of non-transduced cells relative to transduced, which has been documented to occur with viral transduction.^82–84^

With similar CD4/CD8 ratios, Tim3 expression, CAR+ percentage, and central memory percentage, we expected that the two CAR T products would perform similarly in killing cancer cells. We assessed product killing efficacy within an *in vitro* human model system, co-culturing the CAR T-cells with model leukemia cells (Raji cells) and examining cytolysis of Raji cells at 48 hr (**Figure 5f**). Interestingly and importantly, we observed that the CAR T product from the TFF process had nearly twice the cytolysis (∼40%) at 48hr of co-culture compared to static (∼20%). Both conditions had more cytolysis than the no CAR control (Mock, ∼0%), supporting the validity of the assay. This quantitative analysis was consistent with qualitative observations in images, where fewer Raji cells (pink) were observed over time during co-culture with T-cell products from both the TFF and static processes relative to the Raji-only control, supporting cytolysis. Additionally, we observed increasing cell aggregation in the co-cultures, which is not observed with Raji only and T-cell only controls, a potential sign of greater cellular stress and even death as the clumping can be driven by extracellular debris such as sticky nucleic acids.^85^

Given the generally similar critical quality attributes for CAR T-cells produced with the TFF or static processes (**Figure 5e**), we speculate that the increased cytolysis may originate from the shear stress applied during transduction with the TFF process. For example, T-cells activated under shear stress of 5 dynes/cm^2^ for only an hour have been shown to have enhanced TNF-α expression as little as a day^86^ to multiple days later^87^. Further, CD8+ T-cells exposed to shear stress have been observed to have upregulated levels of CD107a, Granzyme B, and Perforin 3 days after shear-mediated activation.^87^ While the sheer stress inside the TFF (∼0.06 dynes/cm^2^) is less than those previously studied (∼0.2-0.6 dynes/cm^2^), the duration of the shear exposure with the TFF is substantially longer (48 hr rather than 40 min), which may have the potential to trigger similar mechanotransduction-related responses at lower shear stress. Overall, the observation of increased killing efficacy for the CAR T product from the TFF processes represents a useful value proposition for the TFF/HCM technology for enhancing cell function during cell engineering and manufacturing applications.

With this integrated workflow now established, opportunities for continued testing include how the TFF enhances transduction with different types of lentivirus, viral vectors, and cells more generally, toward technology translation and establishing value propositions for specific virus types and applications. We found that, even between two lentiviral vectors with the same vector and envelope (HIV-1, VSV-G), there were differences in transduction performance in the TFF and under spinfection, and further testing could elucidate design rules for such concentrating approaches with respect to virus type. Modifications to the hydrogel coating and anti-CD8 ligands also may be explored for tuning cell capture density and TFF size for specific applications. Further, investigation of methods to degrade the gel inside of the TFF, either by manufacturing the TFF with clear resins or introducing other hydrogel degradation methods, would enable this unit operation to be executed in a closed-loop manner. Further, while we suspect that shear within the TFF played a role in the enhanced cytotoxicity of the TFF CAR T-cell product, further assessment of markers associated with cytotoxicity, including TNF-α and IFN-γ levels in the media and expression of Granzyme B, Perforin, CD107a, amongst other markers of function and phenotype will enable insights into how the technology influences the cytotoxicity of T-cells. While CAR T has been the focus of the presented work, the TFF/HCM platform has the potential for broad utility in cell engineering applications leveraging flow and HCM properties for enhancing desired phenotypes and functions.

## 4. CONCLUSIONS

The TFF/HCM platform offers multiple improvements to unit operations within the CAR T-cell manufacturing process. Modulation of cell density enhanced transduction 5-fold or 1.5-fold in the device in comparison to static culture or spinfection, respectively, at relevant low MOIs. TFF transduction simultaneously reduced the average MFI of transduced cells, indicating that the TFF enhances transduction while minimizing vector integrations per cell. Further, the scalability of this platform was demonstrated. Together, these results suggest that TFF transduction could lower the amount of viral vector needed for transduction by up to 5-fold, with the potential to lower production costs and to reduce risk of high VCNs across cell therapy production scales (i.e., autologous or allogeneic). We also showed that this platform could enrich subpopulations, specifically CD8+ T-cells from primary human T-cells via an anti-CD8 HCM/TFF and enhance transduction of the selected population *in situ* with CAR lentivirus. These findings demonstrate how the TFF/HCM platform can directly modulate T-cell CD4+/CD8+ populations to desired therapeutic ratios and integrate unit operations, with the potential for enhanced therapeutic efficacy in addition to the previous cost-saving benefits (i.e., reduced lentivirus). Lastly, a full CAR T-cell manufacturing process was established incorporating activating ligands (All 3:1) with the HCM and integrating it with the TFF for transduction. The generated CAR T product had similar critical quality attributes to those achieved with a static process along with enhanced cytotoxicity, suggesting potential benefits of the flow-based properties of the TFF. Overall, the modular TFF/HCM platform offers a scalable flow– and materials-based strategy for integrating and enhancing multiple unit operations within CAR T-cell manufacturing, with the potential to complement existing manufacturing workflows while improving vector utilization, control over cell populations, and functional product attributes.

## ASSOCIATED CONTENT

### Data Availability Statement

Data will be made available on request.

### Supporting Information

The Supporting Information is available free of charge.

Schematic of CD8 selection workflow within the TFF; functional titers of CAR lentivirus used; representative flow cytometry gating and calculations; cell coverage and surface area calculations; linear regression of Poisson VCN versus mean fluorescence intensity; small and large TFF permeability with error bars; positive and negative CD8 selection mass balances; confocal data showing hydrogel degradation in response to long wavelength UV; expansion data of T-cells in and removed from the TFF; additional replication of data to support the main text figures.

## AUTHOR INFORMATION

### Authors

**Eric D. Slaughter** – *Department of Chemical and Biomolecular Engineering, University of Delaware, Newark DE, 19716,*

**Aida López Ruiz –** *Department of Chemical and Biomolecular Engineering, University of Delaware, Newark DE, 19716,*

**Jacob McCoskey** – *MilliporeSigma, 80 Ashby Rd, Bedford MA 01730*

**Jonathan Steen**– *MilliporeSigma, 80 Ashby Rd, Bedford MA 01730*

**Joseph Almasian**– *MilliporeSigma, 80 Ashby Rd, Bedford MA 01730*

**William S. Trout** – *Department of Chemistry and Biochemistry, University of Delaware, Newark DE, 19716*

**Zaining Yun** – *Department of Chemical and Biomolecular Engineering, University of Delaware, Newark DE, 19716*

**Kartik Bomb** – *Department of Chemical and Biomolecular Engineering, University of Delaware, Newark DE, 19716*

**Paige J. LeValley** – *Department of Chemical and Biomolecular Engineering, University of Delaware, Newark DE, 19716*

**Aparajita Chatterjee** – *MilliporeSigma, 80 Ashby Rd, Bedford MA 01730*

**Tatiana C. Paredes-Santos –** 5301 Stevens Creek Blvd, Santa Clara, CA 95051

**Dustin S. Chang** – *5301 Stevens Creek Blvd, Santa Clara, CA 95051*

**Christina Carbrello** – *MilliporeSigma, 80 Ashby Rd, Bedford MA 01730*

**Abraham M. Lenhoff** – *Department of Chemical and Biomolecular Engineering, University of Delaware, Newark DE, 19716, ORCID: https://orcid.org/0000-0002-7831-219X*

### Author Contributions

EDS: Conceptualization, Data curation, Formal Analysis, Investigation, Methodology, Writing – original draft. ALR: Data curation, Investigation, Methodology, Writing – review & editing. JM: Methodology, Investigation, Resources, Writing – review & editing. JS: Methodology, Investigation, Resources, Writing – review & editing. JA: Methodology, Investigation, Resources, Writing – review & editing. WST: Data curation, Investigation, Methodology, Writing – review & editing. ZY: Investigation, Methodology, Writing – review & editing. KB: Investigation, Writing – review & editing. PJL: Investigation, Writing – review & editing. AC: Methodology, Writing – review & editing. TCPS: Writing – review & editing. DSC: Conceptualization, Funding acquisition, Resources, Supervision, Writing – review & editing. CC: Conceptualization, Funding acquisition, Resources, Supervision, Writing – review & editing. AML: Conceptualization, Funding acquisition, Resources, Supervision, Writing – review & editing. CAF: Conceptualization, Funding acquisition, Project administration, Resources, Supervision, Validation, Writing – review & editing. AMK: Conceptualization, Funding acquisition, Project administration, Resources, Supervision, Validation, Writing – review & editing.

### Notes

Authors JM, JS, JA, AC, and CC were employed by MilliporeSigma. Authors DSC and TCPS were employed by company Agilent Technologies. The remaining authors declare that the research was conducted in the absence of any commercial or financial relationships that could be construed as a potential conflict of interest.

## ACKNOWLEDGENTS

The authors would like to thank and acknowledge Joaquina Somma Valdez and Sam Swedzinski for their helpful discussions regarding work related to the manuscript. This work was performed under a Project Award Agreement from the National Institute for Innovation in Manufacturing Biopharmaceuticals (NIIMBL) and financial assistance award from the U.S. Department of Commerce, National Institute of Standards and Technology (70NANB21H086), as well as partial support from the Institute for Engineering Driven Health at the University of Delaware with support from a NSF Accelerating Research Translation grant (2331440), a National Institutes of Health (NIH) National Institute of General Medical Sciences (NIGMS) grant (R35GM142866A), and from NSF through the University of Delaware Materials Research Science and Engineering Center (DMR-2011824). The authors acknowledge the use of facilities and instrumentation supported by NSF through the University of Delaware Materials Research Science and Engineering Center (DMR-2011824) and the Delaware COBRE programs supported by grants from NIH NIGMS (P20GM104316, 5 P30 GM110758-02). Access to the BC Cytoflex LX within the Delaware Biotechnology Institute was supported by the Institutional Development Award (IDeA) from the NIH’s NIGMS under grant number P20GM103446. The content is solely the responsibility of the authors and does not necessarily represent the official views of the NIH, NSF, or NIIMBL.

## ABBREVIATIONS

ANOVA: Analysis of variance
CAR: Chimeric antigen receptor
GFP: Green fluorescent protein
HCM: Hydrogel coated membrane
MFI: Mean or median fluorescence intensity (defined in relevant sections)
MOI: multiplicity of infection
PEG: polyethylene glycol
PEGMA: polyethylene glycol mono-acrylate
PEGdiPDA: Photodegradable polyethylene glycol diacrylate
TFF: Tangential flow filtration

## Notes

### Competing Interest Statement

The authors have declared no competing interest.

