## Supporting Information for "Harnessing Tangential Flow Filtration and Bioinspired Materials to Enhance Transduction and Select Distinct Populations for Integrated CAR T-Cell Manufacturing"

(1) Chemical and Biomolecular Engineering, University of Delaware, Newark, DE, (2) MilliporeSigma, Bedford, MA, (3) Chemistry and Biochemistry, University of Delaware, Newark, DE, (4) Agilent Technologies, Santa Clara, CA, (5) Biomedical Engineering, University of Delaware, Newark, DE, (6) Materials Science and Engineering, University of Delaware, Newark, DE, and (7) Delaware Biotechnology Institute, Newark, DE

**Corresponding authors:*

Catherine A. Fromen: cfromen@udel.edu

April M. Kloxin: akloxin@udel.edu

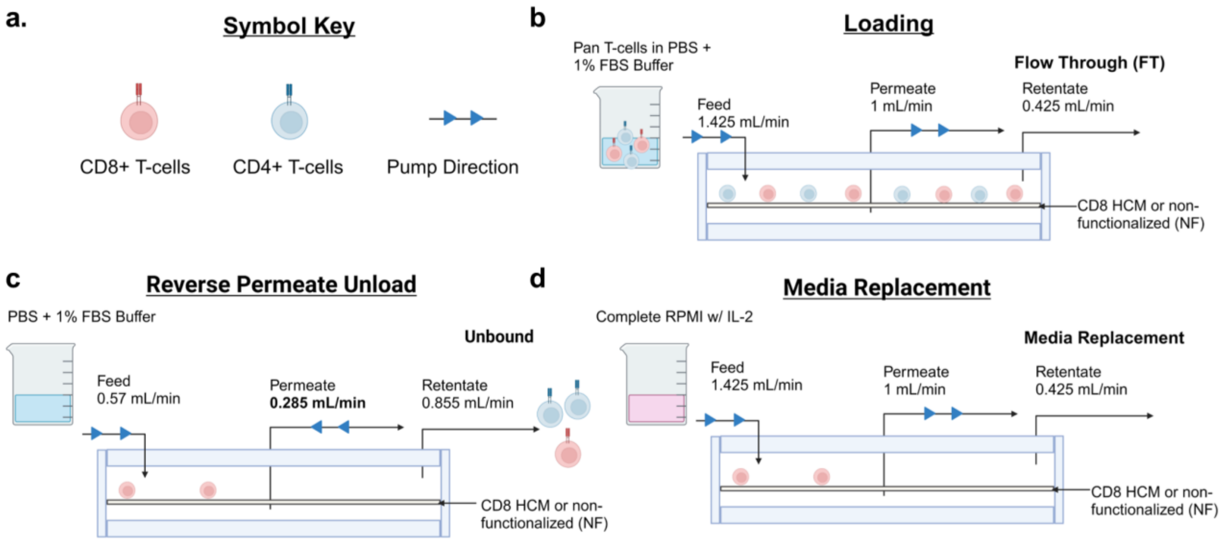


**Figure S1.** Schematic of selection process in TFF. (a) Symbol key for CD8+/CD4+ T-cells and pump directions. (b) Cell loading diagram and flowrates for CD8 selection. (c) Cell unloading diagram and flowrates in CD8 selection. (d) Media replacement diagram and flowrates in CD8 selection. Created with BioRender.com.

**Table S1.** Functional titer assessment of CAR lentivirus

| Experiment when used | Volume | Number of Cells | Dilution Factor | CAR+ % | Assessed Functional Titer |
| --- | --- | --- | --- | --- | --- |
| Selection | 200 μL | $1x10^5$ | 95.2 | 37.7±0.8% | 1.79±0.04 $x10^7$ |
| Activation | 200 μL | $1x10^5$ | 526.4 | 28±2% | 7.4±0.5 $x10^7$ |

Range of linearity for assessment of transduction efficiency through flow cytometry is 20 to 40% transduction efficiency.[41]

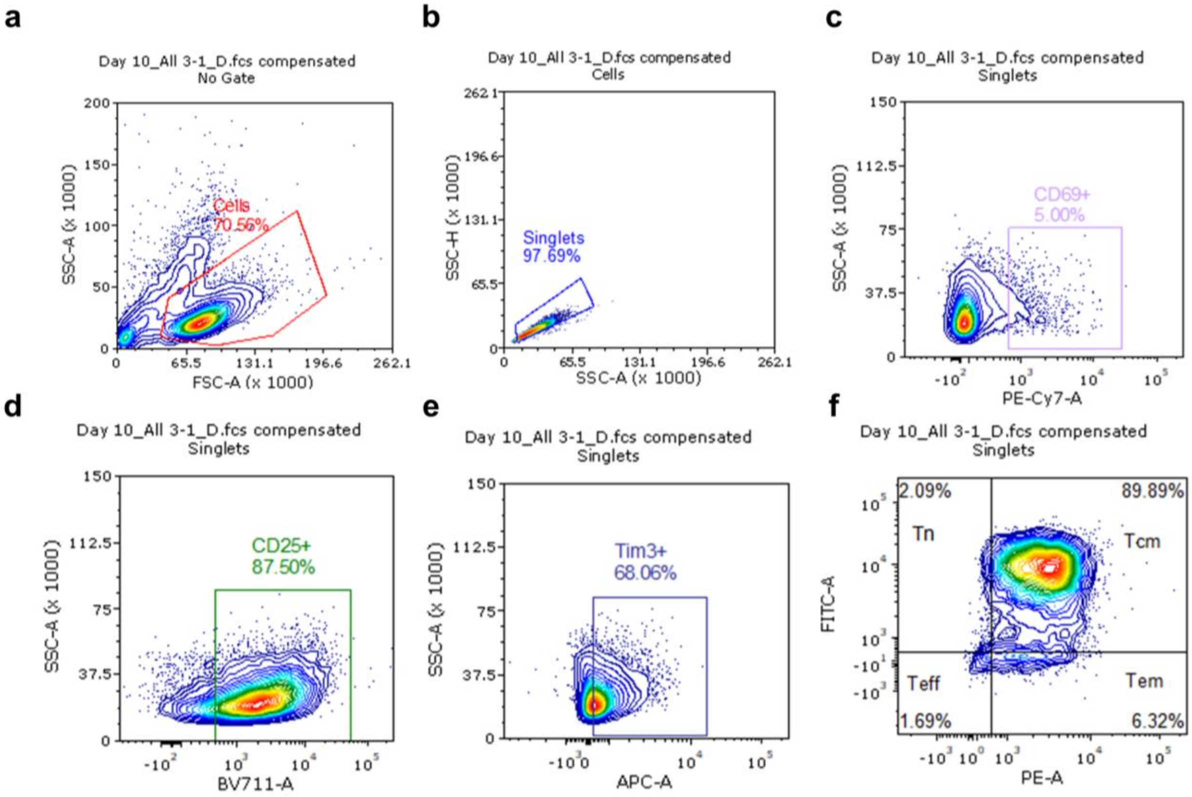


**Figure S2.** Representative gating scheme for T-cell activation, memory, and exhaustion (Day 10, All 3:1 Device). (a) Cells gate for FSC-A versus SSC-A. (b) Singlets gate for Cells, SSC-H vs. SSC-A. (c) CD69+ rectangular gate for Singlets, PE-Cy7-A. (d) CD25+ rectangular gate for Singlets, BV711-A. (e) Tim3+ rectangular gate for Singlets, APC-A. (f) Memory phenotype quadrant gate for Singlets, FITC-A (CD62L) versus PE-A (CD45RO).

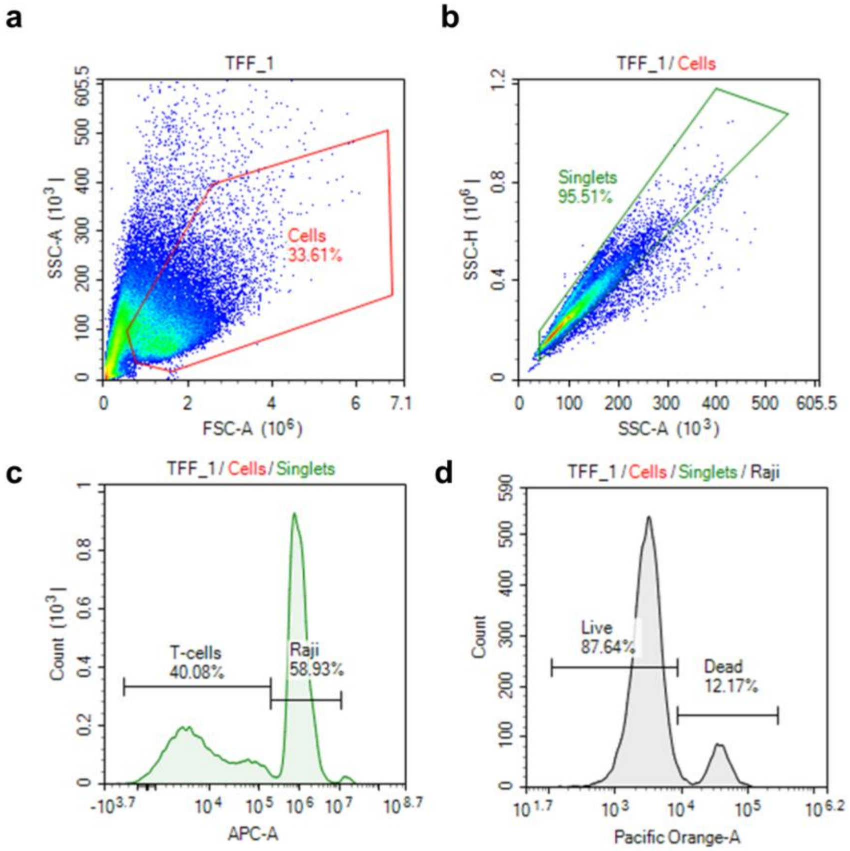


**Figure S3.** Representative gating scheme for killing assay Raji cell counts. (a) Cells gate for FSC-A vs. SSC-A. (b) Singlets gate for Cells, SSC-H vs. SSC-A. (c) Celltracker far red gate for Singlets, APC-A (+ Raji, - T-cells). (d) Zombie yellow gate for Raji cells, Pacific Orange-A (+ Dead, - Live).

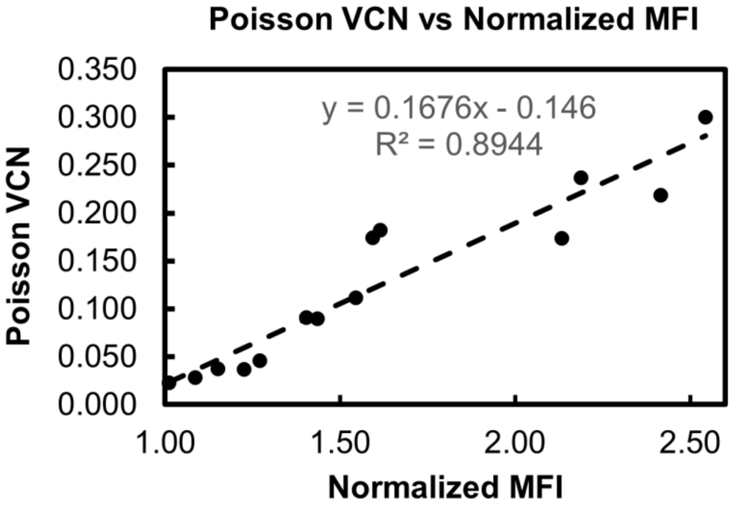


**Figure S4.** Poisson VCN versus normalized mean fluorescence intensity (MFI, normalized to untreated). Poisson calculated VCN (**eq. 4**) and normalized MFI were obtained from 100k static (25% coverage) cells transduced at MOIs of 1, 5, and 15. Linear regression of Poisson VCN and normalized singlet MFI was determined using the least squares method via the LINEST function in Excel. Regression uncertainty in theoretical VCN versus measured VCN was determined through uncertainty propagation of regression slope and intercept errors.

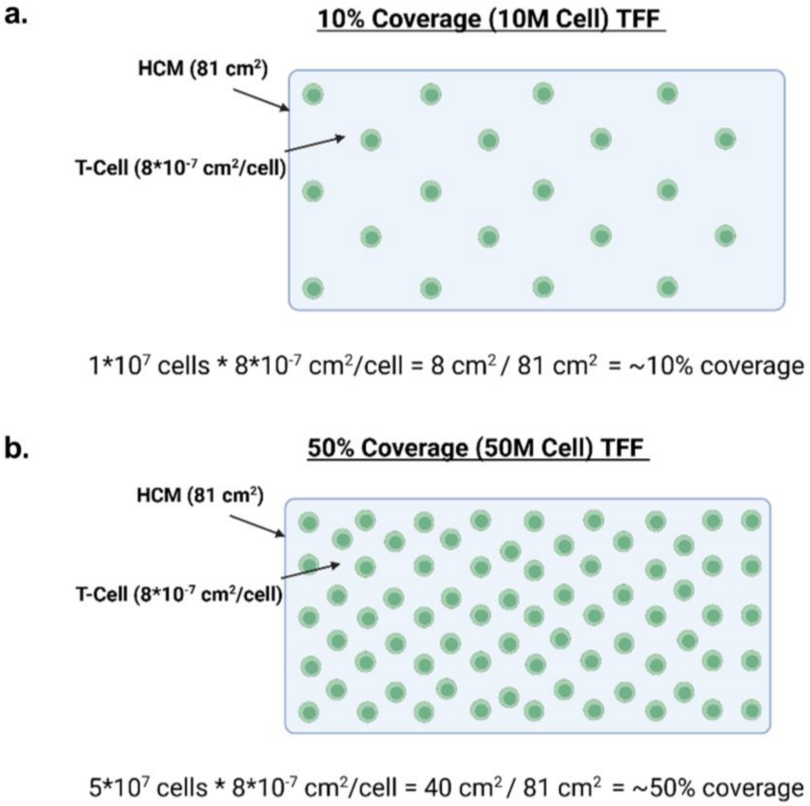



**Figure S5**. Scheme and calculations for determining cell surface coverage. (a) Cartoon representing 10% coverage of T-cells on the HCM (large TFF). HCM active surface area (81 $cm^2$), individual cell 2D surface area for a T-cell (estimated from a 10-micron diameter, ~$8x10^{-7}$ $cm^2$), and total cell count ($1x10^7$ T-cells) were used to estimate the percentage of HCM area covered by T-cells, ~10% (9.88%). (b) The same calculations, but for $5x10^7$ T-cells instead of $1x10^7$. Percentage of HCM area covered by T-cells, ~50% (49.38%). Created with BioRender.com.

**Table S2.** Counts of Jurkats from **Figure 2B.**

| Picture | Threshold% | Particle Size Range ($microns^2$) | Cell Count | Area ($cm^2$) | Ratio |
| --- | --- | --- | --- | --- | --- |
| 10% Coverage TFF | 1.51% | 15-300 | 318 | 0.033 | $\frac{\frac{1294 \text{ cells}}{0.033 \text{cm}^2}}{\frac{318 \text{ cells}}{0.033 \text{cm}^2}} = 4.07:1$ |
| 50% Coverage TFF | 5.00% | 15-300 | 1294 | 0.033 | |

**a** **b**

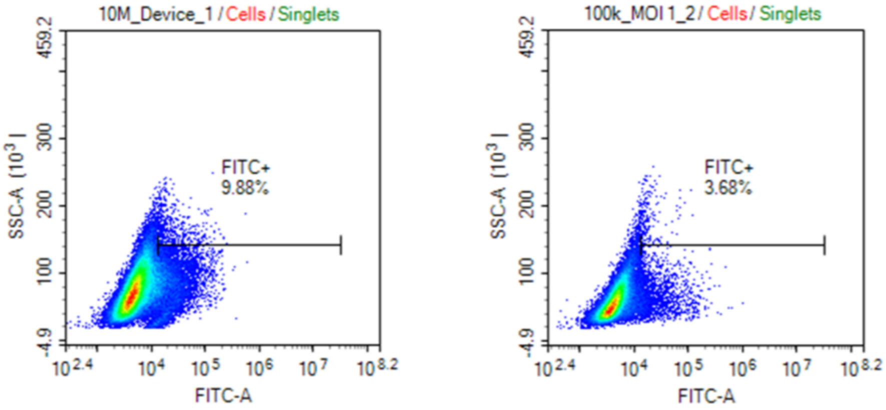


**c**

$$\textbf{Fold Increase} = \frac{\textbf{TFF Transduction}}{\textbf{Static Transduction}} = \frac{\mathbf{9.88}\%}{\mathbf{3.68}\%} = \mathbf{2.68}$$

**Figure S6.** Transduction fold change calculations. (a) 10% coverage TFF transduction efficiency (9.88%). (b) 100k (25% coverage) static transduction efficiency (3.68%). (c) Calculation for transduction fold increase.

**Table S3.** All Statistically Significant Differences **Figure 2d** two-way ANOVA with Tukey’s multiple comparisons tests (alpha = 0.05)

| Tukey's multiple comparisons test | Summary | Adjusted P-Value |
| --- | --- | --- |
| **TFF** | | |
| 10% versus 50% | *** | 0.0003 |
| **10%** | | |
| Static versus Spinfection | ** | 0.0041 |
| Static versus TFF | *** | 0.0009 |
| **25%** | | |
| Static versus Spinfection | * | 0.0161 |
| Static versus TFF | *** | 0.0001 |
| Spinfection versus TFF | * | 0.0342 |
| **50%** | | |
| Static versus Spinfection | ** | 0.0018 |
| Static versus TFF | **** | <0.0001 |
| Spinfection versus TFF | *** | 0.0001 |
| **75%** | | |
| Static versus Spinfection | *** | 0.0002 |
| Static versus TFF | *** | 0.0001 |

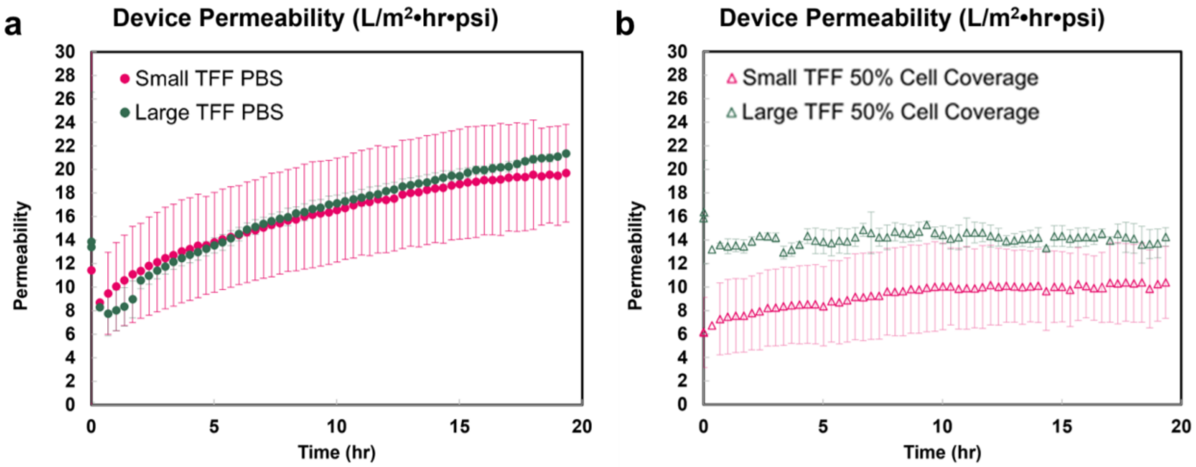



**Figure S7.** Small vs. large device permeabilities with error bars. (a) Membrane permeability for PBS for large and small TFF over 20 hr, mean ± standard error of the mean (N=2). (b) Membrane permeability for 50% cell coverage for large and small TFF over 20 hr, mean ± standard error of the mean (N=2). Small and large TFF formats tested with PBS and media with cells (50% coverage) both show overlapping standard error of the means, suggesting no significant difference in permeability.

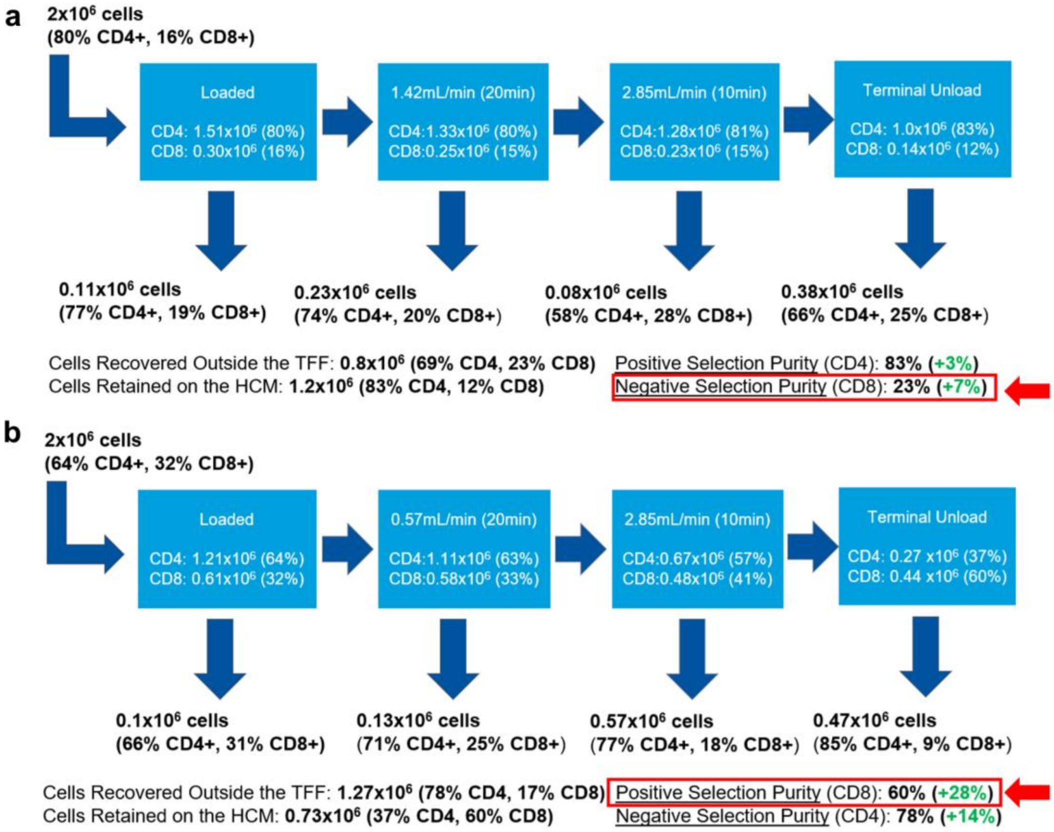


**Figure S8.** Purity of CD8+ T-cells isolated through positive vs. negative selection. (a) CD8 purity of cells isolated through negative selection (CD4 functionalized HCM) in the small format TFF. $2x10^6$ primary T-cells (80% CD4, 16% CD8) were loaded as depicted in **Figure S1b.** Unbound cells were removed with 1% FACS fed directly through the TFF feed without recirculation at different flowrates (no permeate or reverse permeate flow as depicted in the final process in **Figure S1c**). A “Terminal Unload” entailed running the TFF dry by pushing air through the Feed side at 2.85 mL/min followed by washes of the HCM excised from the device. (b) Same process described above with a CD8 functionalized HCM instead for positive selection.

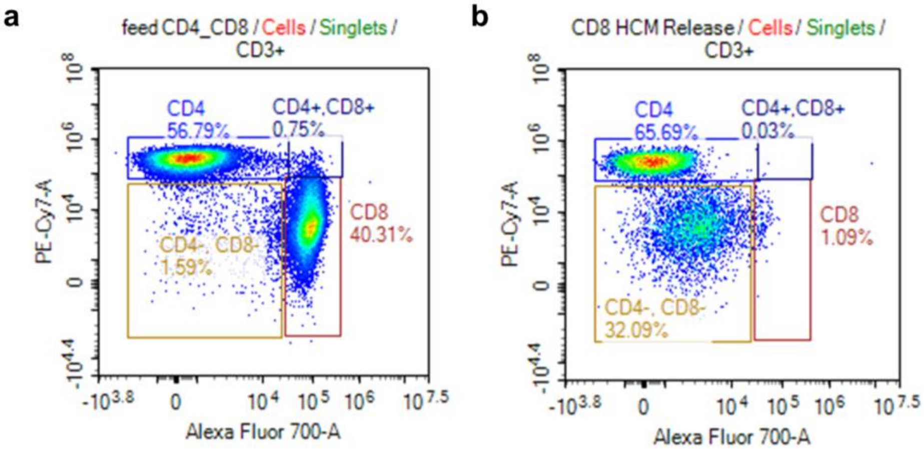


**Figure S9.** Immediate HCM degradation post loading does not show CD8 Enrichment. (a) CD4 (Pe-Cy7-A+, Alexa Fluor 700-A-) and CD8 (Pe-Cy7-A -, Alexa Fluor 700-A +) populations before loading into TFF device for selection. (b) CD4 (Pe-Cy7-A+, Alexa Fluor 700-A-) and CD8 (CD8 is blocked by biotinylated CD8 from hydrogel; Pe-Cy7-A-, Alexa Fluor 700-A-) populations recovered from HCM after immediate degradation (90s) and a single wash with FACS buffer. Populations are similar between feed and HCM, suggesting no CD8 enrichment with immediate capture release.

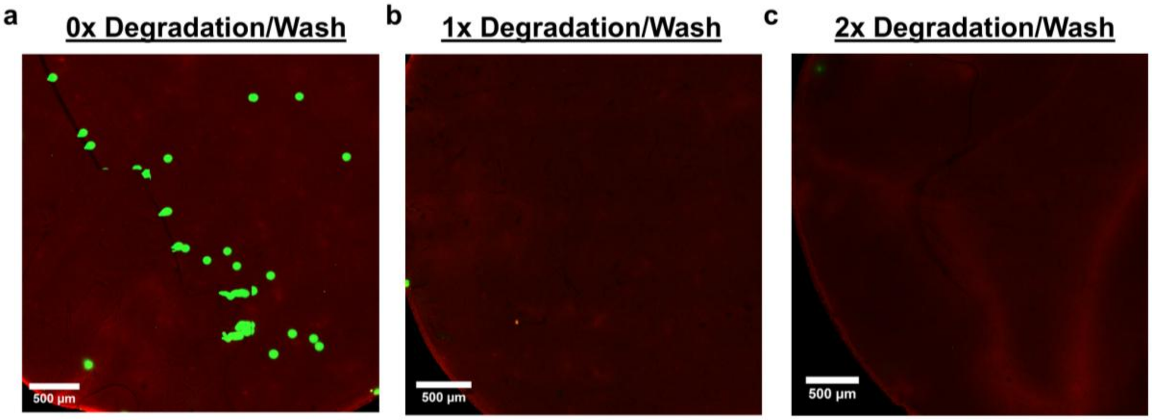


**Figure S10**. Release of microbeads from HCMs with 30s degradation followed by PBS washes. (a) 8mm HCM rounds with 20-micron diameter fluorescent beads (labeled with AF488, green) encapsulated in the hydrogel (labeled with Rhodamine B, red) shown before degradation and washing. (b) 1x 30s of degradation with 365 nm collimated light (5 $mW/cm^2$) followed by pipette washing in a 48 well plate. (b) 2x 30s of degradation with 365 nm collimated light (5 $mW/cm^2$) followed by pipette washing in a 48 well plate. Most microbeads were released from the hydrogel after 1 degradation/wash demonstrating degradation of the hydrogel layer on top of the membrane. After 2 degradation/wash steps the hydrogel is further eroded.

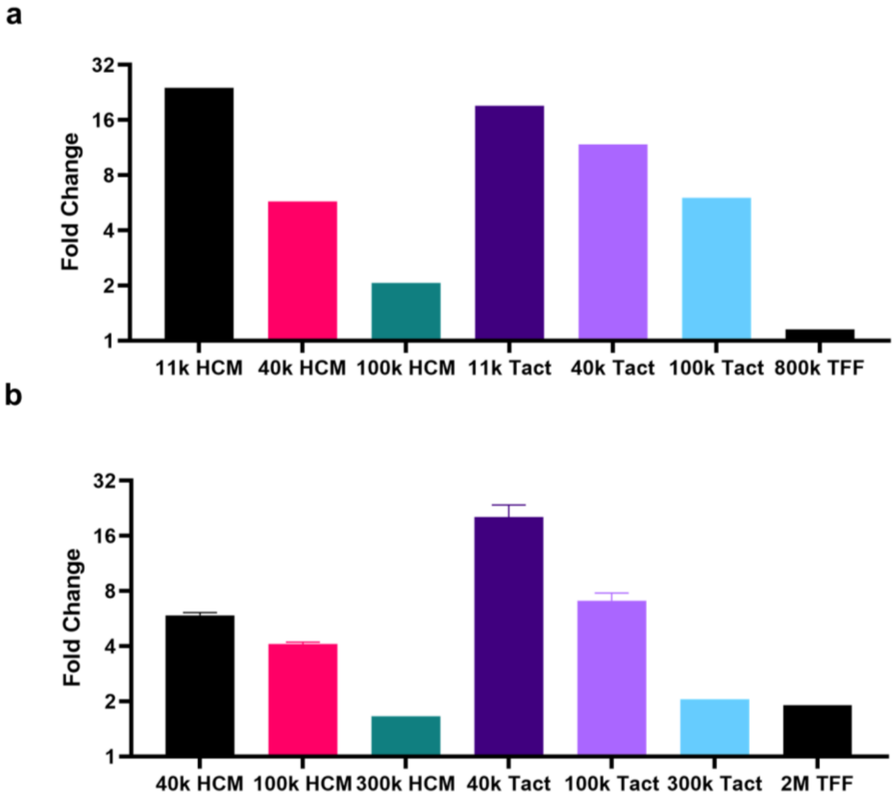


**Figure S11**. T-cell expansion in the TFF over 5 days at low ($8x10^5$, 800k cells) versus high ($2x10^6$, 2M cells) cell density with static controls. (a) Primary T-cells were loaded in a small TFF with a CD3/CD28 functionalized HCM with 15mL of recirculated RPMI with IL-2 (50 IU/mL) and a media replacement in the reservoir on day 3. Static controls of T-cells seeded in 96 well plates with RPMI with IL-2 and either Transact™ (Tact, 1:1000) or 8mm CD3/CD28 HCM rounds (HCM) were also prepared at densities of $1.1x10^4$ (11k), $4x10^4$ (40k), and $1x10^5$ (100k). Fold change represents final cell counts over initial. (b) Same procedure as described above with a higher density of T-cells seeded in the TFF to grow over the same 5-day period (2M) and higher density controls of $4x10^4$ (40k), $1x10^5$ (100k), and $3x10^5$ (300k). Cells seeded in static at 11k and 100k and 40k and 300k had the same cell/$cm^2$ and cell/mL densities, respectively, as they would be for cells in the TFF in their respective experiments.

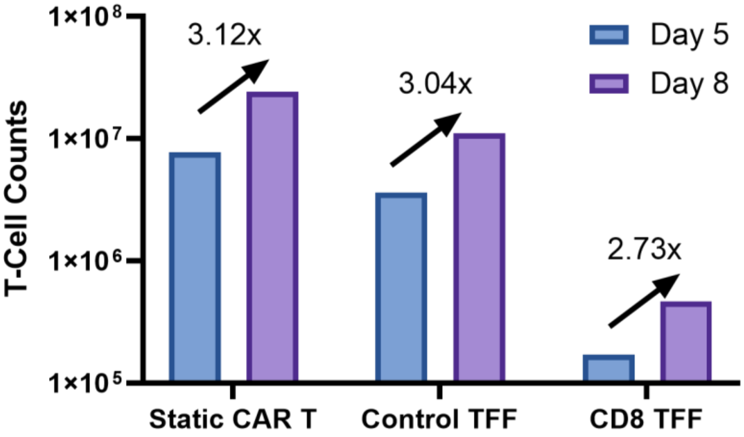


**Figure S12**. Fold change in primary T-cell counts recovered from selection between Day 5 and Day 8 compared to controls. All recovered cells for each condition on Day 5 were cultured in RPMI with IL-2 (50 IU/mL) and TransAct™ (1:1000) at a density of $1x10^6$ cells/mL in untreated well plates under standard incubator conditions (37ºC, 5% CO2). Cells from each treatment show a roughly 3-fold increase in cell count, suggesting similar growth rates during that period.
